# Znf683 links innate-like T cell differentiation to immune surveillance against liver metastasis

**DOI:** 10.64898/2026.12.03.770939

**Authors:** Chuang Zhao, Han-Ying Huang, Xin-Nan Zheng, Jing-Min Zeng, Sheng-Suo Ma, Lin Feng, Lin Tian

## Abstract

Innate-like T cells (ILTCs) are specialized T cell subsets that bridge innate and adaptive immunity, yet their therapeutic potential in cancer immunotherapy remains largely unexplored compared with conventional T cells. By integrating single-cell RNA-seq and TCR-seq data from liver metastases (LvMet) of patients with colorectal cancer, we show that tumor-infiltrating ILTCs deviate from the classical exhaustion paradigm of conventional T cells: rather than becoming exhausted, they adopt a naïve-like phenotype. Differential gene expression analysis, combined with fluorescent lineage tracing in a mouse model of LvMet, identified Znf683 (Hobit), a zinc-finger transcription factor essential for liver ILTC differentiation, whose downregulation is associated with ILTC dedifferentiation in the metastatic microenvironment. Mechanistically, Znf683 remodels the enhancer landscape and restricts chromatin accessibility at naïve-associated loci, thereby enforcing ILTC differentiation and tissue residency. We further show that *in vivo* administration of IL-7 and IL-15 markedly restores Znf683 expression in LvMet-infiltrating ILTCs, whereas genetic ablation of Znf683 largely abolishes the ability of IL-7/IL-15 to promote ILTC differentiation. Collectively, our findings identify Znf683 downregulation as a central defect in tumor-infiltrating ILTCs and demonstrate that restoring Znf683 through IL-7/IL-15 therapy couples ILTC differentiation with immune surveillance to restrict LvMet.

## Introduction

Innate-like T cells (ILTCs) are specialized T cell subsets that, despite undergoing conventional T cell receptor (TCR) gene rearrangement, display innate immune features ^1^. ILTCs fall into two broad categories defined by their TCR composition: γδ T cells and αβ ILTCs, which express γδ TCRs and αβ TCRs, respectively. While γδ T cells can be identified by the γδ TCR, αβ ILTCs are harder to distinguish from conventional αβ T cells, as they both express CD3 and the αβ TCR and share overlapping surface phenotypes. To overcome this technical barrier, antigen-specific tetramers and canonical TCR sequencing have therefore become the standard tools for their identification. With the emergence of single-cell RNA sequencing (scRNA-seq) combined with TCR sequencing (scTCR-seq), it is now feasible to unbiased explore ILTC heterogeneity, which has accelerated our understanding of ILTC biology in cancer ^2^. Establishing their distinct contribution in the physiological and pathological contexts, however, requires rigorous functional comparison with cytotoxic innate lymphocytes such as natural killer (NK) cells.

Unlike conventional T cells, which can be readily sampled from blood, ILTCs are rare in circulation and predominantly reside in tissues such as the gastrointestinal tract, liver, lung, and skin ^3, 4^. Yet the same tissue residency that hinders sampling also positions ILTCs as first-line defenders in disease. In the MMTV-PyMT murine breast cancer model, ILTC numbers expand in pre-cancerous lesions but decline at the late carcinoma stage ^5^, and in patients, ILTC abundance correlates with improved survival ^6^, suggesting a protective role in cancer. Therefore, ILTC-based immunotherapy has been proposed as an alternative strategy, particularly when the cancer immunosurveillance rely on conventional CD8^+^ T cells fail.

Indeed, ILTCs possess features including rapid effector function, tissue-homing tropism, and low risk of graft-versus-host disease, which make them attractive candidates for cancer immunotherapy ^7^. Moreover, ILTCs reportedly express lower levels of PD-1 than exhausted conventional T cells ^5^, suggesting that their dysfunction may be governed by regulatory pathways distinct from conventional T cell exhaustion. A deeper understanding of how ILTCs become paralyzed in tumors could therefore expand their therapeutic application.

Despite the overlapping transcriptomic profiles and surface phenotypes, ILTCs employ specific transcription factors that imprint innate-like programs epigenetically. The BTB-domain factor PLZF (encoded by Zbtb16), for instance, directs the innate effector program of invariant natural killer T (iNKT) and mucosal-associated invariant T (MAIT) cells, whereas T-bet, RORγt, and Eomes specify the effector fates of γδ T cell subsets ^8, 9^. At the tissue-resident end of this spectrum, ZNF683 (Hobit), together with PRDM1 (Blimp1), instructs a transcriptional program of tissue residency in lymphocytes ^10^ and supports the functional maturation of liver-resident innate lymphocytes ^11^. How these differentiation programs behave in the tumor microenvironment, however, remains largely unexplored.

In this study, we define a tumor-suppressive role for ILTCs in liver metastasis (LvMet), a setting marked by strong resistance to immunotherapy ^12^. By integrating scRNA-seq and scTCR-seq data from human colorectal cancer liver metastases and mouse liver malignancy models, we show that ILTC dysfunction in cancer reflects dedifferentiation toward a naïve-like state rather than the terminal exhaustion characteristic of conventional T cells. Prioritized differential expression analysis identified Znf683, a zinc-finger transcription factor linking ILTC differentiation and tissue residency, as a key regulator of this dedifferentiated phenotype. Mechanistically, loss of Znf683 in LvMet-associated ILTCs derepresses naïve-associated genes through epigenetic remodeling. Restoration of Znf683 expression via IL-7 and IL-15 supplementation drives functional differentiation of ILTCs and their anti-tumor activity. These findings demonstrate that the plasticity of ILTCs in cancer, orchestrated by Znf683, can be harnessed for cancer immunotherapy.

## Results

### Innate-like T cells inhibit liver colonization of disseminated cancer cells

To track innate-like T cells (ILTCs), we employed an NK cell reporter mouse model (*Ncr1^Cre^; R26^LSL-GFP^*) and distinguished NK cells from ILTCs using NK1.1 and Ncr1 (NKp46). Ncr1 is expressed on NK cells but not on ILTCs ^13^, whereas NK1.1, encoded by Klrb1c, is expressed on both NK cells and ILTCs in strains such as C57BL/6 ^14^ and therefore cannot by itself distinguish the two populations. Using this system, we detected NK1.1^+^ GFP^−^ cells in multiple organs, with variable frequencies across tissues (**Fig. 1A**). Approximately 90% of ILTCs expressed the αβTCR, and about half were invariant NKT (iNKT) cells, as defined by binding of α-galactosylceramide (α-GalCer)-loaded CD1d tetramers (**Fig. 1B**). To corroborate these flow cytometric findings, we performed single-cell RNA sequencing (scRNA-seq) integrated with single-cell TCR sequencing (scTCR-seq) on fluorescence-activated cell sorting (FACS)-purified NK1.1^+^ cells from normal liver or liver metastases (LvMet) (**Fig. S1A**). TCR transcripts were detected in 45% of hash-tagged GFP^−^ ILTCs but in only 8% of hash-tagged GFP+ NK cells (**Fig. S1D**), and approximately 34% of the TCRs detected in ILTCs used the iNKT-canonical TRAV11-TRAJ18 (Vα14-Jα18) rearrangement (**Fig. S1G**), validating reporter-based identification of ILTCs.

**Figure 1.**
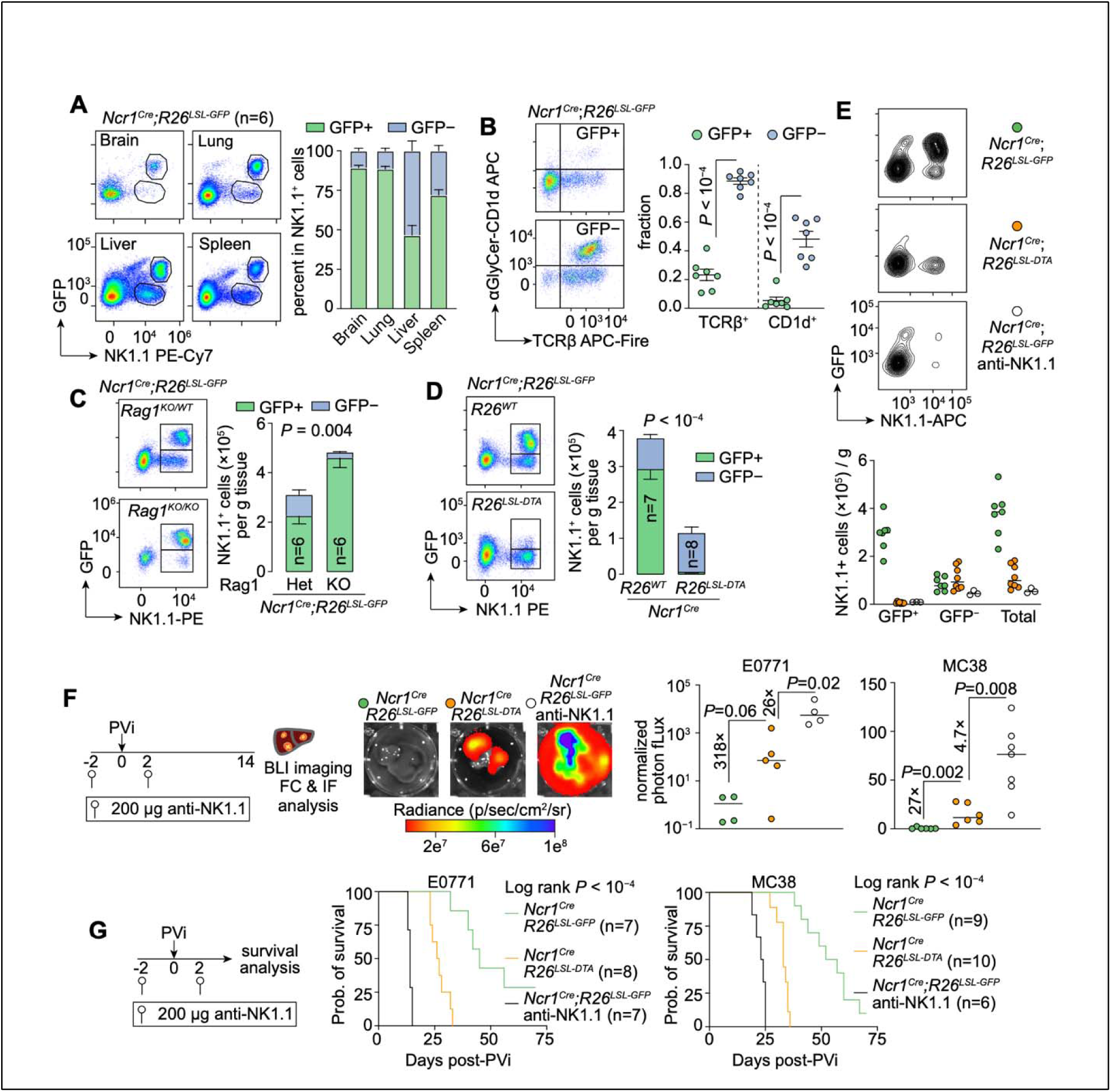
Identification and functional interrogation of ILTCs in liver metastasis (LvMet) **A.** Flow cytometry quantification of NK1.1^+^ NK cells (GFP^+^) and ILTCs (GFP^−^) in *Ncr1^Cre^; R26^LSL-GFP^* mice, revealing variable ILTC frequencies across tissues. **B.** Flow cytometry analysis showing that over 90% of ILTCs were TCRβ^+^ and approximately half bound α-GalCer-loaded CD1d tetramers. **C.** Rag1 knockout, which prevents TCR recombination, reduced GFP^−^ ILTC numbers and was accompanied by a compensatory increase in GFP^+^ NK cell numbers. **D.** Ncr1-driven DTA expression abolished GFP^+^ NK cells while preserving the GFP^−^ ILTC population. **E.** Experimental strategy to delineate the respective contributions of NK cells and ILTCs: Ncr1-driven DTA selectively depletes NK cells, whereas anti-NK1.1 antibody depletes both NK cells and ILTCs. **F,G.** Bioluminescence imaging (**F**) and survival analysis (**G**) of LvMet in NK/ILTC-competent, NK-deficient, and NK/ILTC-double-deficient mice in E0771 and MC38 models. Numbers of animals used for each group are either indicated (**A,C,D,G**) or shown as individual points in the plots (**B,E,F**). *P* values were calculated using two-tailed paired **(B)** and unpaired **(C,D,F)** Student’s *t*-test, and Log rank test (**G**).

We next sought genetic strategies to selectively ablate ILTCs or NK cells. Introducing a Rag1 knockout (*Rag1^KO^*) mutation onto the *Ncr1^Cre^; R26^LSL-GFP^* background largely eliminated NK1.1^+^ GFP^−^ ILTCs (**Fig. 1C**), indicating that, despite their restricted TCR repertoire, ILTC development remains dependent on TCR recombination. Notably, GFP+ NK cells expanded in *Rag1^KO^* mice, suggesting compensatory filling of the vacated lymphocyte niche. Conversely, introducing *R26^LSL-DTA^* into *Ncr1^Cre^; R26^LSL-GFP^* mice selectively ablated Ncr1^+^ NK cells without detectably reducing ILTC numbers (**Fig. 1D**). This dissociation provided a strategy to interrogate ILTC function during incipient metastatic colonization: *Ncr1^Cre^; R26^LSL-DTA^* mice selectively lack NK cells, and administration of anti-NK1.1 antibody, which depletes both GFP^+^ NK cells and GFP^−^ ILTCs, additionally removes ILTCs (**Fig. 1E**).

To examine the function of ILTCs in incipient metastasis, we employed our previously established experimental LvMet models ^15^ by delivering murine breast cancer (E0771) and murine colorectal cancer (MC38) cells engineered to express firefly luciferase into the portal vein. Consistent with the reported tumor-destructive function of NK cells ^16^, NK cell deficiency alone greatly increased metastatic burden and shortened survival, whereas anti-NK1.1 treatment further increased metastatic outgrowth, revealing an anti-tumoral role for ILTCs in LvMet colonization (**Fig. 1F,G**).

### Znf683^+^ ILTCs vanish from liver malignancies

We next investigated how ILTCs change in liver malignancies by analyzing two murine scRNA-seq datasets. In addition to the scTCR-seq dataset from MC38 LvMet described above (**Fig. S1**), we integrated an scRNA-seq dataset of NK1.1^+^ cells isolated from an autochthonous murine hepatocellular carcinoma (HCC) model (**Fig. S2A**).

In both the MC38 LvMet and HCC models, we observed a reduction of CD49a^+^ tissue-resident innate lymphoid cells (trNK/ILC1) and CD49b^+^ conventional NK cells (cNK), accompanied by an expansion of the CD49^+^ CD49b^+^ intermediate population (intILC) (**Fig. S1B,C**, **Fig. S2B,C**), consistent with previous reports of NK cell plasticity in tumors ^17^. Pathway analysis of the differentially expressed genes between ILTCs from adjacent normal liver and from liver malignancies revealed reduced T cell differentiation signaling in tumor-infiltrating ILTCs. Although the top downregulated genes associated with T cell activation differed between the two models (*Ifng*, *Tyrobp*, *Cd10* in MC38 LvMet; *Il2rg*, *Cd40lg*, *Icos*, *Cd44* in HCC), both models shared downregulation of T cell differentiation-associated genes (*Cd3e*, *Znf683*, *Tespa1*, *Cyld*) ^18, 19^ (**Fig. S1E,F**, **Fig. S2D,E**).

Znf683, also known as Hobit, was identified as a Blimp1 homolog ^20^ and is expressed in iNKT cells, ILC1s, and tissue-resident memory T cells ^11, 21^, where it represses chemoattractant receptor expression to promote tissue retention. Although Znf683 deletion does not compromise iNKT cell survival, it partially impairs NKT cell effector differentiation and degranulation ^22^. In both liver malignancy models, Znf683^+^ ILTCs were largely restricted to adjacent normal liver and were scarce among tumor-infiltrating ILTCs (**Fig. S1H**, **Fig. S2F**), suggesting that the differentiation program of tumor-infiltrating ILTCs is impaired in the malignant microenvironment and positioning Znf683 as a candidate regulator of ILTC dysfunction.

### Znf683 downregulation is associated with ILTC dedifferentiation in LvMet

To better understand how Znf683 expression changes in liver malignancies, we assembled ILTCs from the two mouse liver malignancy models (MC38 LvMet and HCC) after removing Ncr1^+^ CD3e^−^ NK cells (**Fig. 2A**). Znf683 expression positively correlated with defined T cell differentiation markers such as *Cxcr6* and *Id2* ^23, 24^, negatively correlated with stem-like T cell markers including *Sell*, *Emb*, and *Tcf7*, and was associated with an increased naïve-like signature score (**Fig. 2B,C**, **Supplementary Table 1**). Moreover, *Znf683* expression aligned well with differentiation pseudotime (**Fig. 2D**), linking *Znf683* expression to the ILTC differentiation state in a LvMet context.

**Figure 2.**
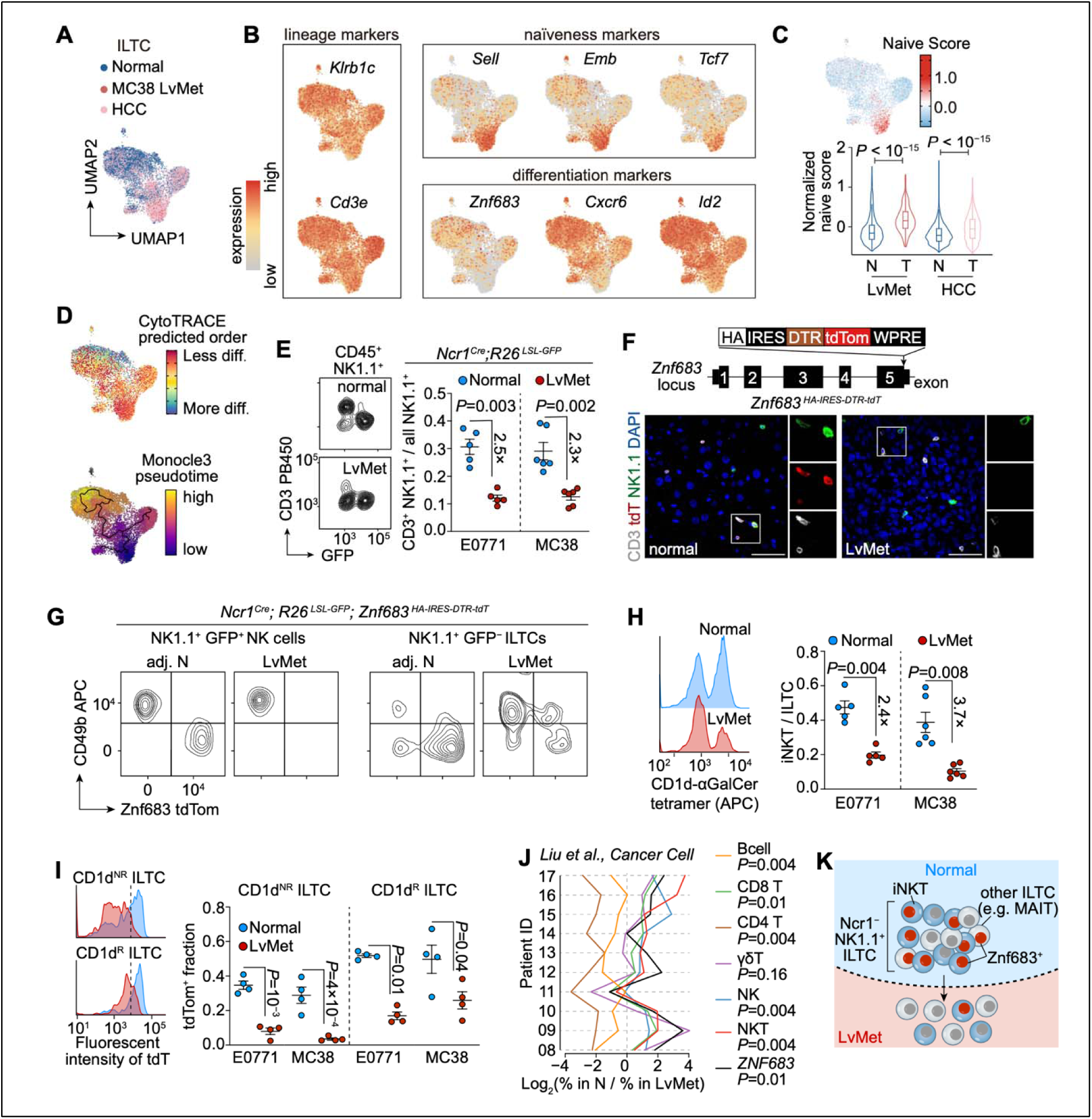
Phenotypic, numerical, and compositional alterations of ILTCs in LvMet. **A.** UMAP embedding of integrated scRNA-seq data from the MC38 LvMet model and the autochthonous HCC model. ILTCs from adjacent normal liver are included for comparison. **B.** Feature plots showing co-expression of Klrb1c (NK1.1) and Cd3e transcripts in the selected cells (left) and expression of naïve/stem-like and differentiation-related genes (right). **C.** Naïve-score feature plot (top) and quantification (bottom) comparing naïve scores of ILTCs from MC38 LvMet or HCC tumors with those from adjacent normal liver. **D.** Pseudotime analysis showing the less differentiated state of ILTCs from tumor tissues. **E.** Flow cytometry quantification of NK1.1^+^ CD3^+^ GFP^−^ ILTCs in E0771 and MC38 LvMet compared with adjacent normal liver. **F.** Schematic of the Znf683^tdTom^ reporter allele (top) and immunofluorescence imaging showing loss of Znf683 (tdTomato) expression in LvMet (scale bar, 50 μm). **G.** Flow cytometry plots showing Znf683 (tdTom) and CD49b expression in GFP^+^ NK cells (left) and GFP^−^ ILTCs (right) from LvMet and adjacent normal liver (adj.N). In addition to reduced numbers, LvMet ILTCs showed markedly decreased Znf683 expression and acquired CD49b. **H.** Flow cytometry quantification of α-GalCer-loaded CD1d tetramer binding showing the decreased fraction of iNKT cells within the ILTC population. **I.** Flow cytometry analysis showing decreased Znf683 expression in both CD1d-tetramer-reactive (CD1d^R^) and CD1d-non-reactive (CD1d^NR^) ILTCs. **J.** Quantification of *ZNF683* expression and changes in the abundances of six cell types in a human colorectal cancer LvMet scRNA-seq dataset. **K.** Schematic summarizing the alterations of ILTCs in LvMet. Numbers of animals used for each group are shown as individual points in the plots (**E,H,I**). *P* values were calculated using two-tailed paired **(E,H,I,J)** and unpaired **(C)** Student’s *t*-test.

We next sought to validate these bioinformatic findings in the E0771 and MC38 LvMet models. The number of NK1.1^+^ CD3^+^ ILTCs was reduced in LvMet compared with adjacent normal liver (**Fig. 2E**). Beyond this numerical reduction, we sought to determine Znf683 expression in LvMet ILTCs. However, because Znf683 is a nuclear factor whose expression cannot be assessed in live cells by routine surface-marker staining, we generated a reporter mouse in which a human influenza hemagglutinin (HA) tag was inserted at the C terminus of endogenous Znf683 and IRES-DTR-P2A-tdTomato-WPRE cassettes were placed downstream of the Znf683 termination codon (**Fig. 2F**), a strategy similar to previously reported Znf683 tracing lines ^11^.

To validate this *Znf683^HA-IRES-DTR-P2A-tdTom-WPRE^* line (hereafter *Znf683^tdTom^*), we crossed it with NK cell reporter lines (*Ncr1^Cre^; R26^LSL-GFP^* or *Ncr1^Cre^; H11^LSL-ZsG^*). Znf683 expression was detected by tdTomato in flow cytometry (**Fig. S3A**) and immunofluorescence imaging (**Fig. S3B**), and by the HA tag in western blot (**Fig. S3C**). A single dose of diphtheria toxin (DT) substantially reduced the frequency of NK1.1^+^ tdTom^+^ cells (**Fig. S3D**), confirming DTR-mediated depletion. To assess tissue residency, we performed parabiosis pairing CD45.2^+^ Znf683^tdTom^ mice with CD45.1^+^ CD68^EGFP^ mice. Although EGFP^+^ mononuclear myeloid cells were detected in the livers of both CD45.1^+^ and CD45.2^+^ parabionts, tdTom^+^ NK1.1^+^ cells were restricted to the CD45.2^+^ liver (**Fig. S3E**), indicating that tdTom^+^ cells are non-circulating, tissue-resident cells. Because both trNK/ILC1 and ILTCs express Znf683, we FACS-purified GFP^+^ tdTom^+^ trNK/ILC1 and GFP^−^ tdTom^+^ ILTCs for epigenetic profiling. Although both populations were tdTom+, they exhibited markedly distinct epigenetic landscapes (**Fig. S3F**), hallmarked by lineage-specific genes such as *Ncr1* for trNK/ILC1 and *Cd3e* for ILTCs (**Fig. S3G**). Collectively, these data confirm the Znf683^tdTom^ reporter for fluorescent tracking, DTR-mediated ablation, and epigenetic profiling of ILTCs.

Using this dual-reporter model (*Ncr1^Cre^; R26^LSL-GFP^; Znf683^tdTom^*), we found that Znf683 expression in LvMet ILTCs was profoundly decreased, accompanied by acquisition of CD49b, a cNK marker (**Fig. 2F, G**). Further analysis of ILTC composition revealed a reduced fraction of CD1d-reactive (CD1d^R^) iNKT cells (**Fig. 2H**), whereas Znf683 expression was decreased in both CD1d^R^ and CD1d-non-reactive (CD1d^NR^) ILTCs (**Fig. 2I**), indicating that Znf683 loss is not confined to a single subset. Mirroring our mouse observations, analysis of a human colorectal cancer LvMet scRNA-seq dataset ^25^ revealed that decreased *ZNF683* expression in iNKT cells was accompanied by coordinated decreases in CD8^+^ T, γδ T, NK, and iNKT cells and increases in B and CD4^+^ T cells (**Fig. 2J**). Collectively, these data reveal reduced numbers, altered composition, and profoundly decreased Znf683 expression in LvMet ILTCs, implicating Znf683 loss in ILTC dedifferentiation during metastatic outgrowth (**Fig. 2K**).

### Conventional T cells and ILTCs adopt divergent dysfunctional states in human colorectal cancer LvMet

To determine whether the dedifferentiation observed in mouse models is conserved in patients, we re-analyzed the human colorectal cancer LvMet scTCR-seq dataset ^25^. Whereas the original study used the TCR information to trace clonal relationships between the primary tumor and LvMet, we leveraged it to classify conventional CD8^+^ T cells and ILTCs (**Fig. 3A**, **Fig. S4A-C**). Consistent with their restricted repertoires, the TCR diversity of MAIT and iNKT cells was far lower than that of conventional CD8^+^ T cells (**Fig. 3B**). ILTCs were also much less frequent in peripheral blood and lymph node than in tissue, consistent with their tissue residency phenotype (**Fig. S4D**), and expressed higher levels of iNKT and MAIT associated genes ^26, 27^ (**Fig. S4E,F**), validating their identification. Strikingly, unlike conventional T cells, which upregulated multiple immune checkpoint genes, LvMet ILTCs expressed these genes at low levels (**Fig. 3C**). Module scoring and pathway analysis further revealed that in ILTCs, the naïve-like signature was inversely correlated with the effector signature, whereas in conventional CD8^+^ T cells, the exhaustion signature was inversely correlated with the effector signature (**Fig. 3D,E**). These findings indicate that conventional T cells lose effector function through exhaustion, whereas ILTCs do so through dedifferentiation toward a naïve-like state, divergent programs converging on T cell dysfunction in the same metastatic microenvironment.

**Figure 3.**
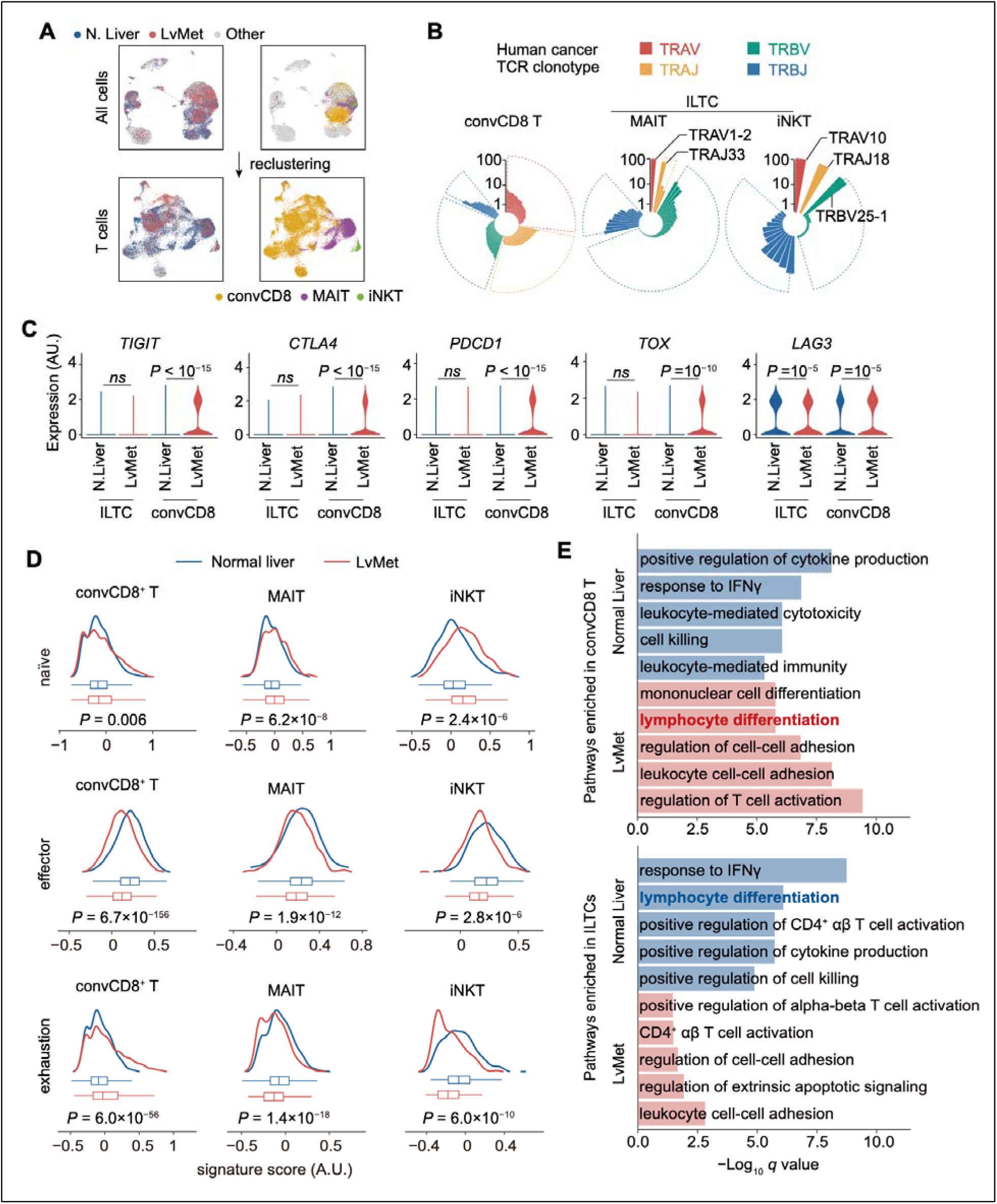
Divergent dysfunctional states of ILTCs and conventional T cells in human colorectal cancer LvMet. **A.** UMAP embedding showing the tissue origins and identities of T cells (convCD8, conventional CD8^+^ T cells). **B.** Circular barplot showing TCR clonotype diversity across T cell types. Compared with convCD8 T cells, TRAV–TRAJ combinations in ILTCs are highly restricted. **C.** Violin plots comparing the expression of five immune checkpoint genes (*TIGIT*, *CTLA4*, *PDCD1*, *TOX*, *LAG3*) in ILTCs and convCD8 T cells from LvMet and normal liver. These genes were upregulated in LvMet convCD8 T cells but barely detectable in LvMet ILTCs (*TIGIT*, *CTLA4*, *PDCD1*, *TOX*), with *LAG3* even lower than in normal-liver ILTCs. **D.** Gene Ontology analysis revealing divergent differentiation programs: ILTCs in LvMet showed reduced differentiation signatures relative to normal liver, whereas convCD8 T cells in LvMet showed enhanced differentiation signatures. *P* values were calculated using Wilcoxon rank-sum test (**C,D**).

### Znf683 is required for ILTC effector differentiation and anti-metastatic function

Given that Znf683 promotes iNKT effector differentiation ^20, 28^ and that its loss coincides with ILTC dedifferentiation in LvMet, we hypothesized that Znf683-dependent effector differentiation underlies ILTC-mediated tumor destruction. To test this, we performed RNA-seq on GFP^−^ NK1.1^+^ ILTCs isolated from normal liver of *Ncr1^Cre^; R26^LSL-GFP^; Znf683^KO/KO^* and littermate controls (*Ncr1^Cre^; R26^LSL-GFP^; Znf683^KO/WT^*) (**Fig. 4A**). Consistent with previous studies ^20, 22, 29^, Znf683 knockout (KO) did not affect iNKT survival or CD1d-tetramer binding (**Fig. S5A**) but significantly reduced trNK/ILC1 numbers (**Fig. S5B**), indicating distinct requirements for Znf683 among innate lymphoid cell populations. Znf683-deficient ILTCs exhibited lower expression of differentiation markers (*Klrb1c*, *Klra9* and *Id2*) ^24, 30^ (**Fig. 4B,C**), as corroborated by gene set enrichment and pathway analysis (**Fig. 4D,E**). Moreover, upon stimulation with IL-15 *in vitro*, or poly(I:C) *in vitro* and *in vivo*, Znf683-deficient ILTCs produced less granzyme than Znf683-competent ILTCs (**Fig. S5C,D**), suggesting that the Znf683-dependent transcriptional program is required for granzyme-mediated effector function during ILTC activation.

**Figure 4.**
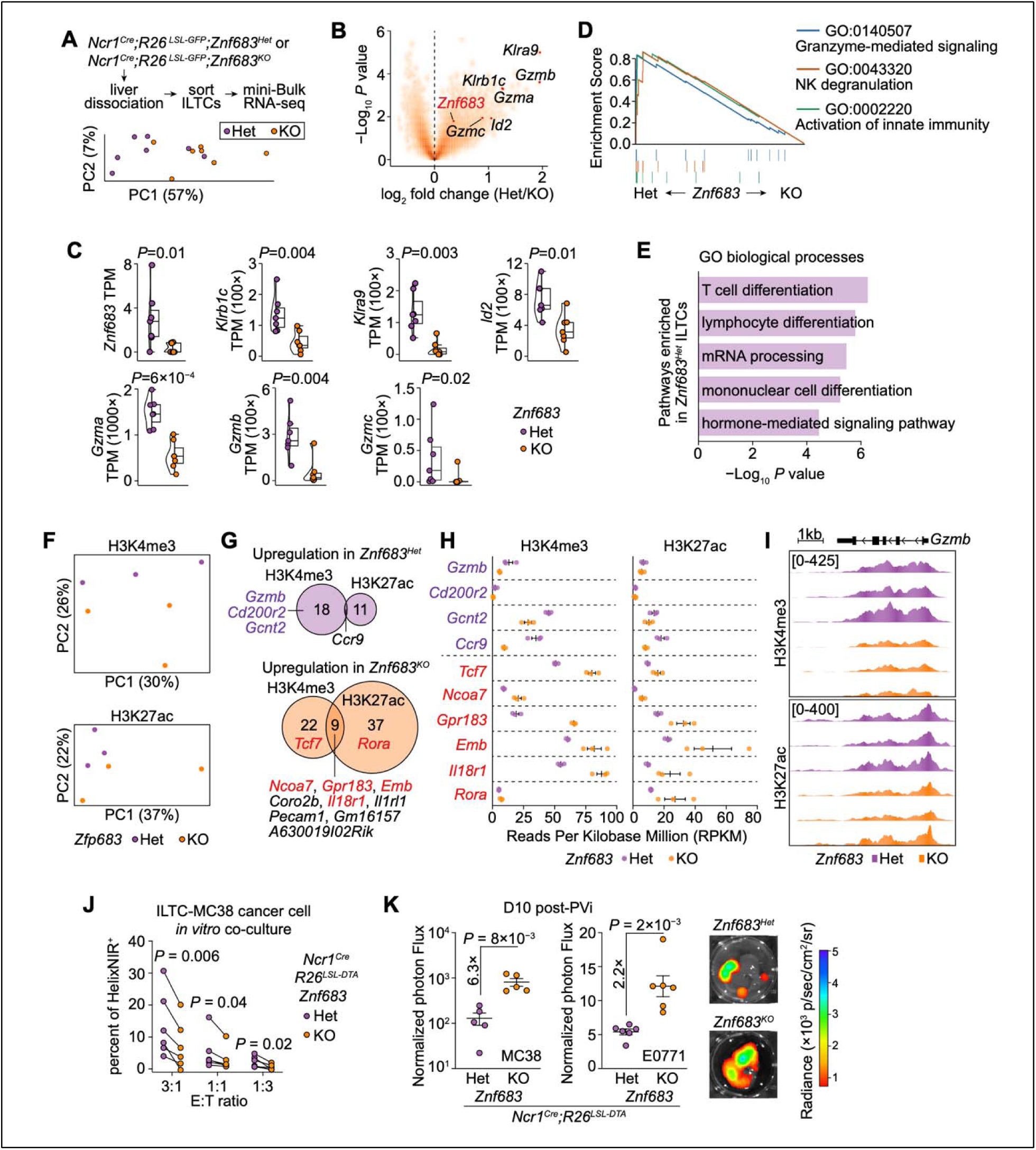
Transcriptomic and epigenetic analyses reveal that Znf683 modulates ILTC differentiation and tumor killing. **A.** Schematic of the experimental design for mini-bulk RNA-seq analysis of ILTCs (top) and PCA of Znf683 heterozygous (Het) and knockout (KO) ILTC samples from normal liver. **B,C.** Volcano plot (**B**) and violin plots (**C**) highlighting differentially expressed genes related to ILTC differentiation. **D.** Gene set enrichment analysis showing decreased granzyme, degranulation, and innate immune activation signatures in Znf683^KO^ ILTCs. **E.** Gene ontology (GO) enrichment analysis showing that the Znf683^Het^ genotype is associated with T cell differentiation programs relative to Znf683^KO^ ILTCs. **F.** PCA plots of the activating histone marks H3K4me3 and H3K27ac showing the distinct epigenetic landscapes of Znf683^Het^ and Znf683^KO^ ILTCs. **G,H.** Venn diagrams (**G**) showing the overlap of genes with increased H3K4me3 and H3K27ac between Znf683^Het^ and Znf683^KO^ ILTCs. Highlighted genes are compared in dot plots (**H**). **I.** Genome browser tracks comparing *Gzmb* peaks in H3K4me3 and H3K27ac CUT&Tag between Znf683^Het^ and Znf683^KO^ ILTCs. **J.** *In vitro* killing assay co-culturing Znf683^Het^ or Znf683^KO^ ILTCs purified from normal liver with MC38 cancer cells at different effector-to-target (E:T) ratios. **K.** E0771 and MC38 liver colonization assays showing that Znf683 loss potentiates metastatic outgrowth even in the NK cell-deficient background, indicating an ILTC-intrinsic requirement for Znf683. Numbers of animals used in each group (**A,C,F,H,K**) or the number of independent experiments (**J**) are shown as individual points in the plots. *P* values were calculated using two-tailed unpaired (**C,K**) and paired (**J**) Student’s *t*-test.

As Znf683 is a transcriptional repressor, like its paralog Blimp1, it is paradoxical that it also promotes effector gene expression. To address this, we performed CUT&Tag for two activating histone marks: H3K27ac, which marks active enhancers, and H3K4me3, which marks active promoters ^31^ (**Fig. 4F**). Notably, genes enriched in innate lymphoid progenitors (*Ncoa7*, *Gpr183*, *Emb*, *Il18r1*) gained both H3K27ac and H3K4me3 in Znf683-KO ILTCs, consistent with de-repression of these progenitor-associated genes upon loss of Znf683-mediated repression (**Fig. 4G**, **Supplementary Table 1**). In contrast, effector genes upregulated during innate lymphoid cell differentiation (*Gzmb*, *Cd200r2*, *Gcnt2*) showed enhanced H3K4me3 but not H3K27ac in KO ILTCs (**Fig. 4H,I**), suggesting that promoter priming remains intact but enhancer activation requires additional regulators, potentially acting directly or indirectly downstream of Znf683.

To determine whether Znf683 modulates ILTC-mediated tumor killing, we crossed the Znf683 KO allele onto the NK-deficient *Ncr1^Cre^; R26^LSL-DTA^* background, thereby eliminating the Znf683-dependent contribution of trNK/ILC1. In an *in vitro* killing assay, the isolated NK1.1^+^ ILTCs purified from these mice and co-cultured with MC38 cancer cells showed reduced tumor cytotoxicity when Znf683 was deficient (**Fig. 4J**), consistent with the increased metastatic burden observed in Znf683-deficient mice in the liver colonization assay (**Fig. 4K**). Although Znf683 is also expressed in tissue-resident memory T cells, the increased metastatic outgrowth in *Ncr1^Cre^; R26^LSL-DTA^; Znf683^KO/KO^* mice is most likely attributable to ILTCs, as the colonization assay spans only 10 days, too brief for de novo tissue-resident phenotype generation and maturation, which requires weeks ^32, 33^.

### IL-7 and IL-15 restore Znf683 expression and the differentiation program of LvMet ILTCs

Inspired by the established roles of interleukin-7 (IL-7) and interleukin-15 (IL-15) in iNKT differentiation *in vitro* ^20^, we sought to test whether these cytokines restore Znf683-mediated ILTC differentiation *in vivo*. Because IL-15-driven lymphocyte expansion is coupled to proliferation, we generated a triple-fluorescent reporter by crossing *Ncr1^Cre^; R26^LSL-GFP^; Znf683^tdTom^* mice with a cell proliferation marker Ki67 reporter line *Ki67^BFP^*, in which TagBFP is knocked into the endogenous Ki67 locus. This system allowed simultaneous tracking of NK cells (NK1.1^+^ GFP^+^), ILTCs (NK1.1^+^ GFP^−^), Znf683 expression (tdTomato), and proliferation (BFP) (**Fig. 5A**). Consistent with previous studies of IL-15 in NK cells and ILTCs ^34, 35^, IL-15 treatment significantly increased the numbers of NK cells and ILTCs in both E0771 and MC38 LvMet models (**Fig. 5B**). IL-7, in contrast, increased NK cell and ILTC numbers only in the MC38 LvMet model. Ki67 tracing explained this discrepancy: IL-7 alone increased the frequency of Ki67+ ILTCs in MC38 LvMet but not in E0771 LvMet (**Fig. 5C**), suggesting that the proliferative response of ILTCs to IL-7 is tumor context-dependent. Intriguingly, IL-7 alone did not affect Znf683 expression in ILTCs, IL-15 alone increased it, and the combination further enhanced it (**Fig. 5C**), suggesting that IL-7 potentiates IL-15-driven Znf683 restoration.

**Figure 5.**
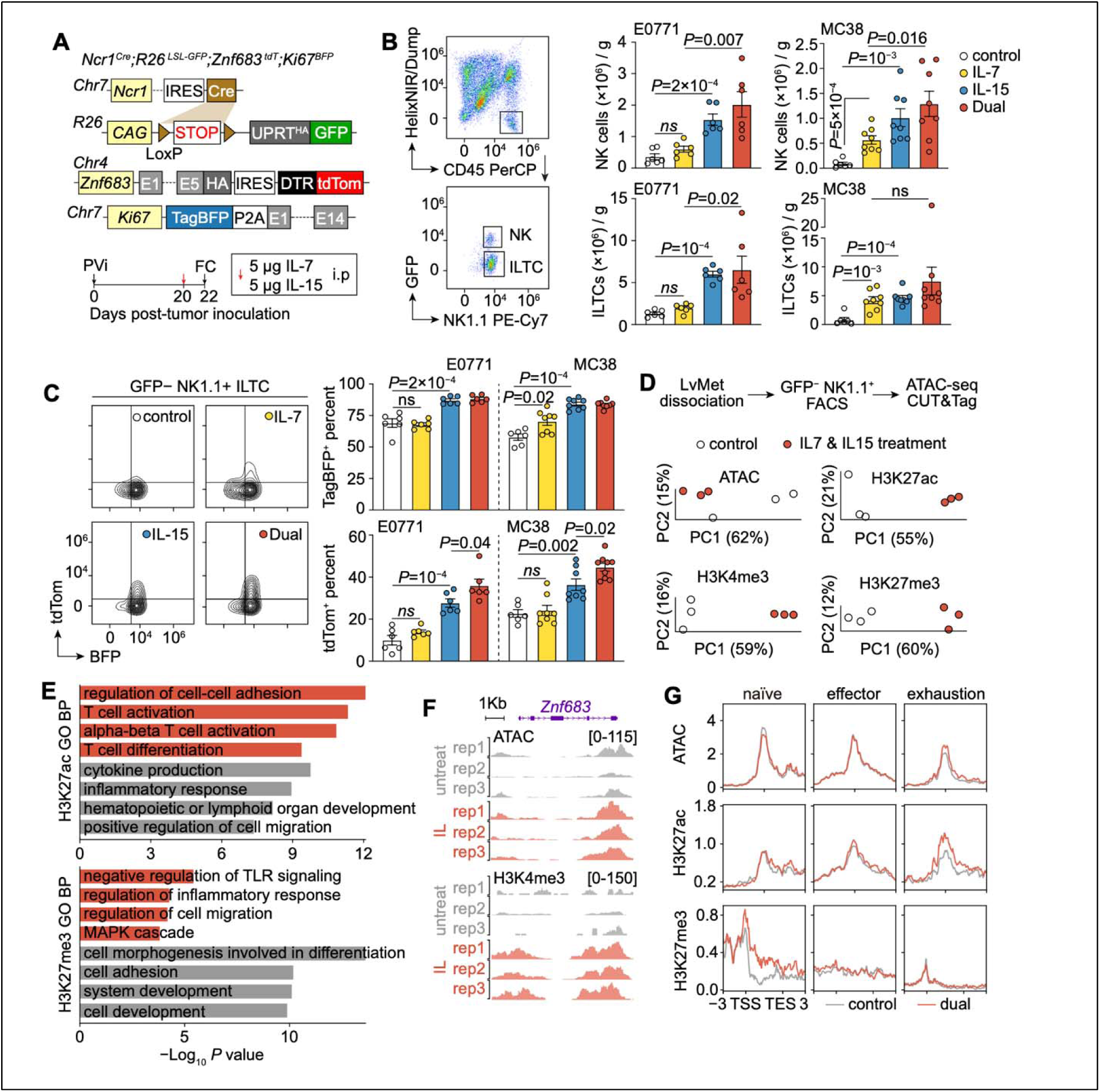
IL-7 and IL-15 restore Znf683 expression and the differentiation program of LvMet ILTCs. **A.** Schematic of the triple-fluorescence mouse model for NK cell (GFP), Znf683 (tdTom), and proliferation tracking (BFP). Mice bearing E0771 or MC38 LvMet were intraperitoneally (i.p) injected with 5 μg IL-7 and 5 μg IL-15 diluted in PBS two days prior to tumor harvest for flow cytometry (FC) analysis. **B.** Flow cytometric quantification of LvMet-infiltrating NK1.1^+^ GFP^+^ NK cells and NK1.1^+^ GFP^−^ ILTCs under IL-7/IL-15 dual treatment, IL-7 alone, IL-15 alone, or PBS control. **C.** Flow cytometry analysis of proliferation (BFP) and Znf683 (tdTomato) expression in ILTCs under the treatments described in (**B**), in E0771 and MC38 LvMet models. **D.** Schematic of the epigenetic profiling of IL-7/IL-15-treated or PBS-treated ILTCs purified from the E0771 LvMet model (top). PCA plots for the indicated histone marks (H3K27ac, H3K4me3, H3K27me3) are shown below.. **E.** Gene ontology analyses revealed a gain of T cell activation and differentiation programs upon IL-7/IL-15 treatment, reflected by enhanced H3K27ac at the associated loci, and a loss of T cell migration programs, reflected by gain of the repressive mark H3K27me3 at migration-related loci. **F.** Genome browser tracks comparing chromatin accessibility at the *Znf683* locus between the indicated ILTC groups. **G.** Profile plots comparing naïve-like, effector-differentiation, and exhaustion signatures across chromatin accessibility (ATAC-seq), the activating mark H3K27ac, and the repressive mark H3K27me3 in the indicated ILTC groups. Numbers of animals used in each group are shown as individual points in the plots (**B,C,D**). *P* values were calculated using two-tailed unpaired Student’s *t*-test (**B,C**) (ns, not significant).

To understand how IL-7/IL-15 treatment restores Znf683 expression, we performed epigenetic profiling, ATAC-seq and CUT&Tag for two activating markers (H3K27ac and H3K4me3) and one repressive marker (H3K27me3) (**Fig. 5D**). Strikingly, gene ontology (GO) analysis of genes with increased chromatin accessibility and increased H3K27ac revealed significant enrichment of T cell activation and differentiation programs upon IL-7/IL-15 treatment, whereas cell migration programs showed reduced accessibility and activation but gained the repressive H3K27me3 mark, consistent with enforced tissue residency (**Fig. S6A**, **Fig. 5E**). Differential transcription factor footprinting further revealed IL-7/IL-15 enhanced binding of T cell differentiation factors, including T-bet (TBX21) and Eomes ^36^, and reduced binding of progenitor-associated factors such as C/EBPα (CEBPA) and C/EBPδ (CEBPD), which act as brakes during early T cell development and restrain migration and tissue infiltration ^37, 38^ (**Fig. S6B,C**, **Supplementary Table 1**).

In line with the upregulation of differentiation genes in ATAC-seq, chromatin accessibility and H3K4me3 at the Znf683 locus increased upon IL-7/IL-15 treatment (**Fig. 5F**). Notably, the silencing of naïve-associated genes and the activation of differentiation genes proceeded through distinct epigenetic mechanisms: loss of naïve-associated gene expression was achieved mainly through acquisition of the repressive mark H3K27me3, whereas activation of differentiation genes occurred through acquisition of the activating mark H3K27ac (**Fig. 5G**). Collectively, these data indicate that IL-7/IL-15 restores Znf683 expression and re-establishes the ILTC differentiation program through coordinated, locus-specific epigenetic remodeling.

### IL-7/IL-15 and Znf683 jointly promote ILTC differentiation and restrict LvMet

To determine whether IL-7/IL-15 promotes ILTC differentiation through Znf683, we treated NK-deficient Znf683-KO mice (*Ncr1^Cre^; R26^LSL-DTA^; Znf683^KO/KO^*) and littermate Znf683-heterozygous (Het) controls (*Ncr1^Cre^; R26^LSL-DTA^; Znf683^KO/WT^*) with IL-7/IL-15 or PBS, and purified ILTCs for ATAC-seq two days later (**Fig. 6A**). In PBS-treated controls, 94.1% of peaks (n=76,077) showed no significant difference between Znf683-heterozygous and Znf683-KO ILTCs; this fraction decreased to 86.8% (n=82,344) after IL-7/IL-15 treatment (**Fig. 6B**). Because IL-7/IL-15 restores Znf683 expression in LvMet ILTCs, the treatment-induced increase in genotype-dependent peaks likely reflects Znf683-dependent cytokine responses. Indeed, IL-7/IL-15 treatment increased genotype-dependent peaks in both directions: peaks more accessible in Znf683-Het ILTCs rose from 3,669 under PBS to 5,698 after treatment, whereas peaks more accessible in KO ILTCs rose from 1,121 to 6,814 (**Fig. 6B**). Analysis of genes associated with genotype-dependent peaks (**Fig. 6C**) revealed enhanced cell differentiation and adhesion programs (**Fig. 6D**), supporting a central role for Znf683 in the IL-7/IL-15-induced differentiation program.

**Figure 6.**
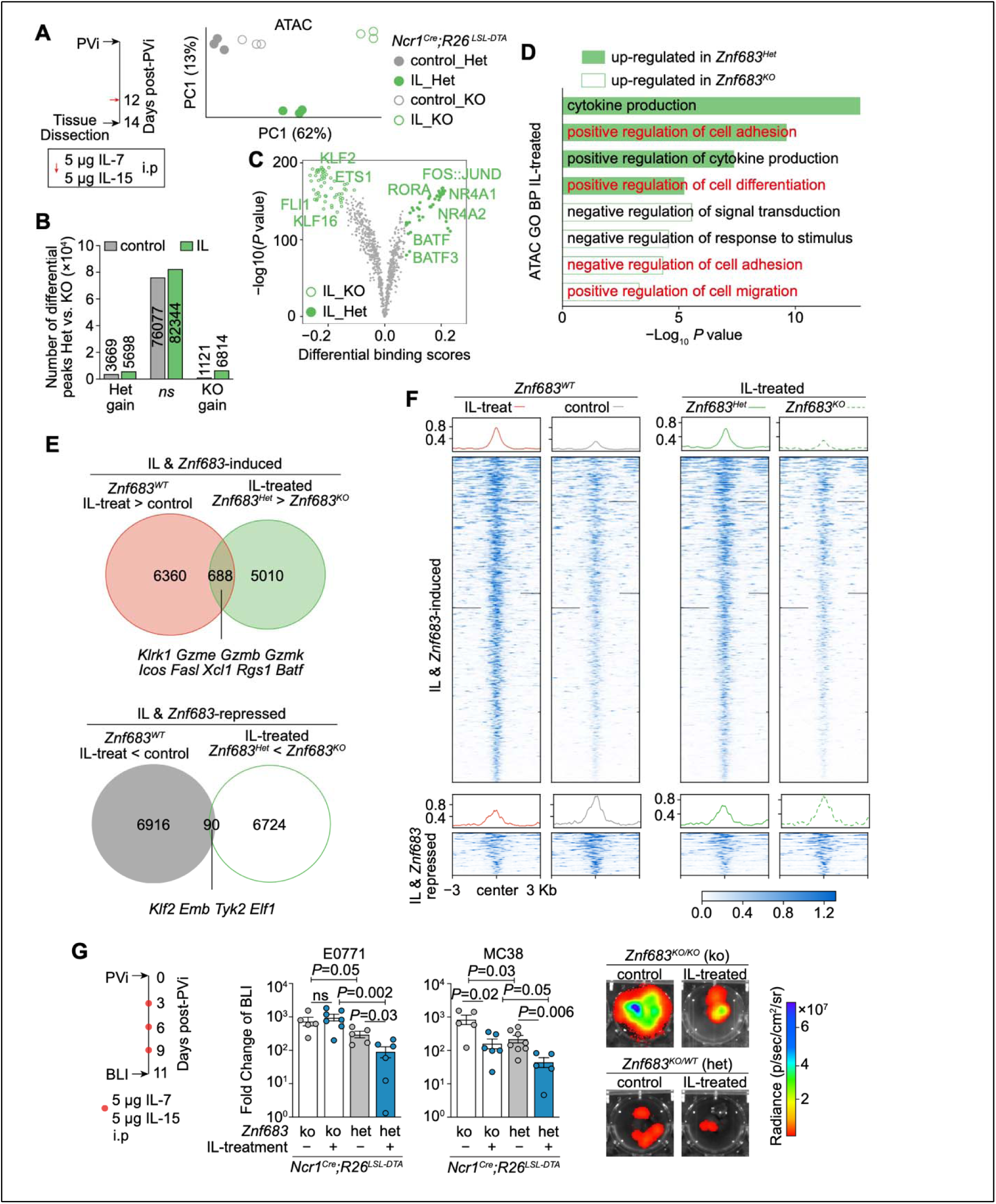
IL-7/IL-15 and Znf683 jointly promote ILTC differentiation and restrict LvMet. **A.** Schematic of the experimental design. IL-7/IL-15 was intraperitoneally injected into E0771 LvMet-bearing NK-deficient (*Ncr1^Cre^; R26^LSL-DTA^*) mice two days prior to tumor harvest (left). Chromatin accessibility was assessed by ATAC-seq in IL-7/IL-15-treated (IL) versus PBS-treated (PBS) ILTCs and in *Znf683^Het^* versus *Znf683^KO^* genetic backgrounds (right). **B.** Comparison of differential peak numbers across *Znf683^Het^* and *Znf683^KO^* genetic backgrounds under IL-7/IL-15 treatment (IL) or PBS control. **C.** Volcano plot comparing differentially accessible genes between *Znf683^Het^* and *Znf683^KO^* ILTCs upon IL-7/IL-15 treatment. Genes with enhanced chromatin accessibility in *Znf683^Het^* ILTCs are shown as solid dots; genes with enhanced accessibility in *Znf683^KO^* ILTCs as open circles. **D.** Gene ontology (GO) analysis of biological processes (BP) enriched in *Znf683^Het^* and *Znf683^KO^* ILTCs upon IL-7/IL-15 treatment, linking Znf683 function to enhanced cell differentiation and reduced cell migration downstream of IL-7/IL-15 signaling. **E,F.** Venn diagrams (**E**) and profile plots with heatmaps (**F**) showing peaks that are both IL-7/IL-15-induced and Znf683-dependent. **G.** Liver colonization assays in E0771 and MC38 models showing that both IL-7/IL-15 treatment and Znf683 competence limit metastatic outgrowth, with the combination being most effective. Numbers of animals used in each group are shown as individual points in the plots (**A,G**). *P* values were calculated using two-tailed unpaired Student’s *t*-test (**G**) (ns, not significant).

We also observed that, although IL-7/IL-15 imposed a highly coordinated response in both NK-deficient (*Ncr1^Cre^; R26^LSL-DTA^*) and NK-competent (*Ncr1^Cre^; R26^LSL-GFP^*) (**Fig. S6D**), NK cell ablation reduced the number of IL-7/IL-15-dependent peaks by approximately twofold (**Fig. S6E**). GO analysis of the peaks lost in the NK-deficient background revealed enrichment of activation and differentiation programs together with reduced migration. These data suggest that NK cells, including trNK/ILC1 and cNK, act as amplifiers of the IL-7/IL-15-induced differentiation program in ILTCs, indicating the cooperative crosstalk between different innate lymphoid populations.

We next defined the core genes of the Znf683-orchestrated IL-7/IL-15 response using two criteria: (1) accessibility changed after IL-7/IL-15 treatment, and (2) the change was stronger in Znf683-Het than in Znf683-KO ILTCs. Overlapping these criteria yielded 688 peaks (573 genes) co-induced by IL-7/IL-15 and Znf683 and 90 peaks (84 genes) co-repressed (**Fig. 6E,F**). Although these peaks represent a small fraction of all IL-7/IL-15- or genotype-dependent peaks, they are biologically coherent: the co-induced genes (*Klrk1*, *Gzme*, *Gzmb*, *Gzmk*, *Fasl*) are related to degranulation and tumor killing, whereas the co-repressed genes are enriched for progenitor-associated (*Emb*) and migration-associated (*Klf2*) programs ^39^ (**Fig. 6E, Supplementary Table 1**).

Building on this epigenetic framework, we determined the combined effect of IL-7/IL-15 and Znf683 on LvMet outgrowth. After portal vein injection of tumor cells, we treated Znf683-KO mice and littermate controls with IL-7/IL-15 or PBS every three days. Although IL-7/IL-15 treatment or Znf683 competence alone each exerted partial tumor inhibition, mice with competent Znf683 and IL-7/IL-15 treatment exhibited the lowest tumor burden (**Fig. 6G**). Collectively, these data demonstrate that ILTC differentiation and immune surveillance are maximal when IL-7/IL-15 signaling and Znf683 are both present, revealing their cooperative control of LvMet.

## Discussion

In this study, we combined fluorescent reporter tracing, genetic ablation, and Znf683 knockout (KO) to reveal that functional differentiation and immune surveillance are coupled in innate-like T cells (ILTCs) through the zinc-finger transcription factor Znf683. The loss of Znf683 in both human and mouse LvMet ILTCs suggests that dedifferentiation, rather than the terminal exhaustion characteristic of conventional T cells, hallmarks ILTC dysfunction. This observation fits the framework in which T cell functionality follows an inverted-U relationship with differentiation state ^40, 41^ : LvMet ILTCs sit at the naïve/stem-like pole, whereas conventional T cells drift toward exhaustion. Notably, whereas a stem-like phenotype in conventional T cells predicts better therapeutic responses ^42, 43^, de-repression of stemness genes following Znf683 loss marks ILTC dysfunction, the same “stemness” axis carries opposite implications in the two lineages.

To restore Znf683 expression, we administered IL-15 and IL-7 to promote redifferentiation *in vivo*. Although IL-15 alone was sufficient to expand ILTCs and NK cells, the addition of IL-7 further enhanced Znf683 restoration. This combination may have clinical implications: one reason IL-15 trials have underperformed is its short serum half-life ^44^, despite impressive expansion of CD8^+^ T cells and NK cells, and inclusion of IL-7 in future IL-15-based regimens merits testing. Another concern is whether IL-15, which signals through the shared IL-2Rβ receptor, could drive terminal exhaustion in conventional T cells ^45^. Co-administration of immune checkpoint inhibitors may address this. In support of this strategy, SAR445877, a fusion protein combining a PD-1 antibody with a detuned IL-15, showed promising outcomes in early-phase clinical trials for advanced solid tumors ^46^.

A key question for future study is how Znf683 links tissue residency, functional differentiation, and tumor immune surveillance, three characteristics that are also tightly linked in tissue-resident memory T cells ^47^. A previous study overexpressing N-terminally V5-tagged Znf683 in cultured mouse CD8^+^ T cells found that Znf683 binding sites highly overlap with those of Blimp1 ^10^. In this study, we knocked an HA tag into the C terminus of endogenous Znf683, aiming to map its binding sites *in vivo*. Although western blotting detected HA-tagged Znf683, CUT&Tag based on the HA tag did not yield specific signal, suggesting that the antibody fails to engage the tagged epitope *in situ*, possibly because of limited epitope exposure in the chromatin-bound complex. Moreover, the three and four C2H2 zinc-finger domains in mouse and human ZNF683, respectively, may be insufficient for stable DNA binding on their own, implying that co-mediators are required for Znf683-mediated transcriptional repression. Identifying Znf683-interacting proteins by *in vivo* proximity labeling ^48^ is a promising approach. Collectively, our study identifies Znf683 as a key factor orchestrating the tumor-destructive function of ILTCs and reveals that ILTCs follow a differentiation trajectory distinct from that of conventional T cells. Therapeutic strategies that respect this divergence, restoring differentiation rather than merely reinvigorating exhausted cells, may be required to harness the full power of innate and adaptive immunity in cancer.

## Materials and methods

### Cell culture

The murine triple-negative breast cancer (TNBC) line E0771 (CH3 Biosystems, #94A001) and the murine colorectal carcinoma line MC38 (iCell, #m032) were maintained in RPMI-1640 (Thermo Fisher, #C11875500BT) supplemented with 10 μM HEPES (HyClone, #SH30237.01) and high-glucose DMEM (Thermo Fisher, #C11995500BT), respectively. Both media were supplemented with 10% fetal bovine serum (Gibco, #A3160802), 1× penicillin-streptomycin-amphotericin B (BioSharp, #BL142A), and 2 mM L-glutamine (Gibco, #25030081). To enable bioluminescence imaging, both lines were transduced with a firefly luciferase construct (Addgene plasmid #19166, a gift from Eric Campeau and Paul Kaufman).

Cultures were kept at 37 °C under humidified 5% CO_2_ and screened routinely for mycoplasma (Vazyme, #D101).

### Animal use

All animal procedures were approved by the Institutional Animal Care and Use Committee (IACUC) at the Sun Yat-sen University Cancer Center (Protocol Number: L025504202108022, L025504202107004 and L025504202211002).

Commercially obtained transgenic mice included *CD68^EGFP^*(#026827) and *CD45.1* (#033076) (both from Jackson Laboratory), *Znf683^KO^*(#T017093), *Rag1^KO^* (#T004753) and *R26^LSL-DTA^*(#T009408) (all from GemPharma), *Ncr1^Cre^* (Biocytogen, #110127), *H11^LSL-ZsG-RSR-tdTom^* (denoted as *H11^LSL-ZsG^*, SMOC, NM-KI-200319).

*R26^LSL-UPRT-HA-P2A-sfGFP-IRES-rtTA-WPRE^ (denoted as R26^LSL-GFP^*) has been described previously ^15^. *Ki67^tagBFP-P2A^* (denoted as *Ki67^BFP^*) and *Znf683^HA-IRES-DTR-P2A-tdTom^* (denoted as *Znf683^tdTom^*) were custom-generated for this study. In brief, 5 ng μl^−1^ Cas9 mRNA, 2 ng μl^−1^ gRNA targeting *Znf683* (5’-CGGAATCCAAGGGAAAGCAG-3’ and 5’-TCGGAATCCAAGGGAAAGCA-3’) or *Ki67* (5’-CCCGACGGCCGGGCGGACCA-3’ and 5’-CGGGCGGACCATGGCGTCCT-3’), and 10 ng μl^−1^ targeting vector containing 3.3 kb at both 5’ and 3’ homologous arm of the *Znf683* or *Ki67* were injected into the pronuclei of C57BL/6 J one-cell stage zygotes, which were transplanted into pseudo pregnant females. F0 chimeric were then screened by PCR, and the positive F0 founders were then crossed once with C57BL/6J wild-type mice to obtain genetically engineered F1 offspring.

Because no germline leakage of *Ncr1^Cre^* was observed, dual homozygous *Ncr1^Cre/Cre^; R26^LSL-GFP/LSL-GFP^* were maintained. On this background, *Rag1^KO^* or *Znf683^KO^* alleles were introduced to produce *Rag1^KO/WT^; Ncr1^Cre/Cre^; R26^LSL-GFP/LSL-GFP^* or *Ncr1^Cre/Cre^; R26^LSL-GFP/LSL-GFP^; Znf683^KO/WT^*, which were crossed with *Rag1^KO/KO^* or *Znf683^KO/KO^* mice to assess the effect of blocking TCR recombination (**Fig. 1C**) and of Znf683 ablation (**Fig. 4**), respectively. *Ncr1^Cre/Cre^; R26^LSL-GFP/LSL-GFP^* is also crossed with *R26^LSL/DTA/LSL-DTA^* or with *Znf683^tdTom/tdTom^; Ki67^BFP/BFP^* to examine the effect of NK-depletion on ILTC numbers (**Fig. 1D**) or the effect of IL-7/IL-15 on ILTC differentiation (**Fig. 5**). To determine the role of Znf683 in metastatic outgrowth, *Ncr1^Cre/Cre^; R26^LSL-GFP/LSL-GFP^; Znf683^KO/WT^* mice were crossed with *R26^LSL/DTA/LSL-DTA^; Znf683^KO/KO^* mice (**Fig. 4K** and **Fig. 6G**).

Although GFP^+^ NK cells were readily detected by flow cytometry in *Ncr1^Cre^; R26^LSL-GFP^* mice, GFP could not be detected by immunofluorescence, likely because its low intrinsic brightness. ZsGeen (*H11^LSL-ZsG^*) was therefore used as the NK cell reporter for **Fig. S3B**.

### Mouse tumor models

Portal vein injection and hydrodynamic tail vein injection were carried out as previously described ^15^. Ketamine (100 mg/kg)/xylazine (10 mg/kg) were used for anaesthesia. After injection, the peritoneum was sutured and the skin closed with wound clips, which were removed 7 days later.

To establish experimental liver metastases (LvMet), E0771 breast cancer or MC38 colorectal cancer cells were injected into the portal vein of NK-competent mice (*Ncr1^Cre^; R26^LSL-GFP^*): 5×10^5^ cells (1×10^7^ cells ml^−1^ in 50 μl PBS) per animal via a 31-gauge needle. Liver metastasis samples were collected between days 21 and 24 after injection.

In NK-deficient mice (*Ncr1^Cre^; R26^LSL-DTA^*), the cell dose was reduced to 2×10^5^ (4×10^6^ cells ml^−1^ in 50 μl PBS), delivered through the portal vein with the same 31-gauge needle. LvMet samples were collected between days 10 and 14 after injection.

For the spontaneous hepatocellular carcinoma (HCC) model, hydrodynamic tail vein injection was used to deliver plasmids driving Myc overexpression together with TP53 knockout (Addgene #129775, #20207, and #59910, gift from Amaia Lujambio, John Ohlfest, and Tyler Jacks, respectively) to the liver. HCC tissues were harvested between days 30 and 42 after injection.

### Frozen section and immunostaining

Mice were euthanized by CO_2_ inhalation, and perfusion was initiated after confirming loss of the withdrawal reflex in the hind limbs. Animals were transcardially perfused through the left ventricle with 10 ml of ice-cold PBS containing 10 μg ml^−1^ heparin, continuing until the liver blanched. Harvested tissues were placed immediately into ice-cold 4% paraformaldehyde (PFA) and fixed overnight at 4 °C with gentle agitation. Following three PBS washes, samples were cryoprotected in 30% (w/v) sucrose in PBS overnight at 4 °C, embedded in OCT (Sakura), immediately frozen on dry ice, and sectioned at 8 μm on a Leica CM1850 cryostat.

After rinsing in PBS, frozen sections were blocked for 1 h at room temperature in PBS containing 0.1% Triton X-100, 1% BSA, and 10% normal donkey serum. Sections were then incubated overnight at 4 °C with the following primary antibodies: anti-NK1.1 (#39197, CST, 1:200), anti-CD3 (Clone 17A2, #100201, Biolegend, 1:100), and anti-tdTomato (ARG55724, arigo, 1:500). Species-appropriate fluorescent secondaries (Cy3 or Alexa Fluor 647; Jackson ImmunoResearch) were applied for 1 h at room temperature, followed by DAPI counterstaining (Biolegend). To suppress tissue autofluorescence, sections were treated with TrueVIEW Autofluorescence Quenching Kit (Vector Labs) according to the manufacturer’s instructions. Immunofluorescence images were acquired on a Zeiss LSM 980 confocal microscope.

### Bioluminescence imaging of liver metastases

Liver metastasis burden was monitored by non-invasive bioluminescence imaging immediately after portal vein injection (within 1 h, for normalization) and at the experimental endpoint by ex vivo imaging of dissected livers. For *in vivo* imaging, mice received a retro-orbital injection of 1.5 mg D-luciferin (GoldBio, #LUCK-1; 15 mg ml^−1^ in PBS), and images were acquired within 1-2 min of injection using an IVIS Spectrum system with Living Image software v4.2 (PerkinElmer). At endpoint, mice were euthanized by CO_2_ inhalation, perfused with PBS containing 10 μg ml^−1^ heparin and 0.15 mg ml^−1^ D-luciferin, and livers bearing metastasese were dissected and imaged *ex vivo* in 35-mm cell culture dishes. Photon flux was quantified with a rectangular region of interest over the liver of each mouse in the supine position for *in vivo* images, and with a circular region of interest matching the edge of the 35-mm dish for ex vivo images. *In vivo* signal intensity was used to normalize metastatic burden and calculate fold change.

### Tissue dissociation

The mice were euthanized by CO_2_ and perfused as described in the “**Frozen section and immunostaining**” section. LvMet nodules and adjacent normal tissues were dissected and briefly minced with scissors. Tissue fragments were transferred into C-tube (Miltenyi) containing digestion buffer (1× RPMI, 1 mg ml^−1^ Collagenase A (Sigma, #10103586001), 0.1 mg ml^−1^ DNase I (Sigma, #10104159001) and 1% heat-inactivated FBS) and mechanically dissociated on a Single-cell Suspension Dissociator (RWD Life Science). The “Tumor_3” program was run three times, each followed by a 15-minute incubation at 37 °C. The resulting suspension was pass through a 70-µm cell strainer into 2 ml ice-cold RPMI medium to stop the reaction. Cellular debris and red blood cells were removed by the Debris Removal Solution (Miltenyi, #130-109-398) and 1× RBC Lysis Buffer (Biolegend, #420301), respectively, following the manufacturer’s instructions.

### Flow cytometry analysis

Single-cell suspensions were prepared as described in the “Tissue Dissociation” section. Aliquots of 0.1 to 0.5×10^6^ cells were incubated for 15 min at 4 °C with 100 µl FACS staining buffer (1.5% FBS and 0.5% BSA in PBS) with TruStain FcX PLUS anti-mouse CD16/32 antibody (#156604, 1:100) and True-Stain Monocyte Blocker (#426102, 1:100) (both from Biolegend). Cells were then stained for 25 min at 4 °C with the following antibodies (1 μg ml^−1^): anti-CD45 (clone 30-F11 for most analysis; clone QA17A26 for HashTag labeling in scTCR-seq), anti-CD45.2 (clone 104), anti-CD45.1 (clone A20), anti-CD11b (clone M1/70), anti-TCRβ (clone H57-597), anti-NK1.1 (clone PK136, #108707), anti-CD49a (clone Ha31/8), anti-CD49b (clone DX5). Lineage markers were detected with biotinylated anti-CD19 (clone 6D5), anti-Gr1 (RB6-8C5), anti-F4/80 (CI:A3-1), revealed with BV421-(#405226) or APC-conjugated streptavidin (#405207). Dead cells were excluded with DAPI (#422801) and HelixNP NIR (#425301) (all from Biolegend).

For intracellular detection of granzyme expression, approximately 1×10^6^ single cells were resuspended in 100 µl X-Vivo 15 medium supplemented with 10% heat inactivated FBS, 1× GlutaMAX, 1× penicillin-streptomycin-amphotericin B, 55 nmol μl^−1^ β-mercaptoethanol, 1× sodium pyruvate and 1× non-essential amino acid (NEAA), 1× Protein Transport Inhibitor Cocktail (ThermoFisher, #00-4980-93) and incubated for 2 hours at 37°C. Granzymes were detected intracellularly using the Foxp3/Transcription Factor Staining Buffer Set (ThermoFisher, #00-5523-00) with the following antibodies: anti-granzyme A (ThermoFisher, #17-5831-80), anti-granzyme B (ThermoFisher, #17-8898-80) and anti-granzyme C (Biolegend, #150811). Dead cells were excluded using ZombieViolet (Biolegend, #423113).

Compensation was performed with UltraComp eBeads (ThermoFisher, #01-2222-42), and absolute cell numbers were determined with Precision Count Beads (Biolegend, #424902). Cells were analyzed or sorted using either the Beckman CytoFLEX or MoFlo Astios EQ, respectively. All data were analyzed using FlowJo v10.

### *In vivo* treatment of Diphtheria toxin, poly(I:C), and interleukin

Lyophilized diphtheria toxin (DT, List Laboratories, #150) was reconstituted in sterile water to a final concentration of 1 µg µl^−1^, aliquoted, and stored at −80°C until use. Repeated freeze-thaw cycles were avoided. A single dose of 200 ng DT was administered intraperitoneally one day prior to liver dissociation (**Fig. S3D**).

The synthetic RNA duplex Poly(I:C) (HMW; InvivoGen, #tlrl-pic) was reconstituted in sterile PBS to a final concentration of 1 µg µl^−1^. Mice were injected intraperitoneally with 200 µg poly(I:C) to activate ILTCs, and flow cytometry intracellular staining of granzymes was performed 24 hours later (**Fig. S5D**).

Lyophilized murine IL-15 (PeproTech, 210-15-01M) and IL-7 (Novoprotein, CC73-1mg) were reconstituted in sterile water to a final concentration of 2 µg µl^−1^. Following reconstitution, both cytokines were aliquoted and stored at −80°C until use. For each mouse, 2.5 µl of IL-15 stock solution (5 µg) and 2.5 µl of IL-7 stock solution (5 µg) were diluted in 100 µl of sterile PBS and administered via intraperitoneal injection as indicated in **Fig. 5A** and **Fig. 6A,G**.

### *In vitro* ILTC stimulation

Approximately 1×10^6^ cells from single cell suspension were resuspended in 100 µl X-Vivo 15 medium supplemented with 10% heat inactivated FBS, 1× GlutaMAX, 1× penicillin-streptomycin-amphotericin B, 55 nmol μl^−1^ β-mercaptoethanol, 1× sodium pyruvate and 1× non-essential amino acid (NEAA), incubated for 4 hours at 37°C. 20 ng μl^−1^ IL-15 or 100 μg ml^−1^ poly(I:C) were used for *in vitro* ILTC stimulation. 1× Protein Transport Inhibitor Cocktail was added for the final 2h of incubation to block granzyme secretion and enhance intracellular staining intensity.

### *In vitro* ILTC killing assay

ILTCs were isolated from normal livers of *Znf683^KO^* or littermate *Znf683^Het^* controls on the NK-deficient background (*Ncr1^Cre^; R26^LSL-DTA^*) and pre-enriched by magnetic-activated cell sorting. Briefly, single cell suspensions were stained with FITC-conjugated anti-CD45 (#103107) and APC-conjugated anti-NK1.1 (#108709) (both from Biolegend). The NK1.1 antibody-labeled cells were incubated with anti-APC microbeads (Miltenyi, #130-090-855). APC^+^ (NK1.1^+^) cells were enriched on LS magnetic columns before FACS purification of DAPI^−^ FITC^+^ APC^+^ cells.

ILTCs (10,000−20,000) sorted from pooled livers of 3−5 mice aged 8−10 weeks were used as effector cells. Purity and exact number of ILTCs were determined by post-sorting analysis. Effectors (ILTCs) and targets (MC38 cancer cells) were combined at the indicated E:T ratios in triplicate wells of a round-bottom 96-well plate (**Fig. 4J**) and incubated for 12 h at 37 °C. Target-cell death was quantified as the percentage of HelixNIR^+^ MC38 cells, with wells lacking ILTCs serving as blanks to estimate baseline MC38 death.

### Mini-bulk transcriptomic sequencing and analysis

Lineage-negative DAPI^−^ CD45⁺ NK1.1⁺ ILTCs (5,000 to 10,000 cells) were fluorescence-activated cell sorted from *Ncr1^Cre^; R26^LSL-GFP^; Znf683^KO/KO^* and *Ncr1^Cre^; R26^LSL-GFP^; Znf683^KO/WT^* mice. Full-length transcriptome libraries were generated with the Single Cell Full Length mRNA Amplification Kit (N712, Vazyme) following the manufacturer’s instructions: RNA was reverse transcribed into cDNA and the transcriptome amplified by PCR, after which sequencing adapters were added using the TruePrep DNA Library Prep Kit (TD501, Vazyme). Libraries were sequenced on an Illumina NovaSeq 6000 with 150-bp paired-end reads.

Raw reads were trimmed with Trimmomatic (v0.39) and mapped to the GRCm38 transcriptome index with STAR (v2.6.1a). Gene-level expression was quantified from the alignments using RSEM (v1.3.3). Downstream analyses, including read normalization, principal component analysis, and differential expression testing, were performed in R with DESeq2 (v1.44.0).

### Library preparation of epigenetic profiling

Purification of ILTCs from either *Znf683^Het^* or *Znf683^KO^* genetic background was described in “***In vitro* ILTC killing assay**” section. 5,000−20,000 ILTCs were purified by FACS sorting for ATAC-seq and CUT&Tag-seq. Transposase accessibility and transcription factor binding were profiled using an ATAC-seq kit (#N248) and a CUT-Tag kit (#N259, both from NovoProtein), respectively, according to manufacturer’s instruction. The following antibodies were used for CUT&Tag assay: anti-Histone H3 acetyl K27 antibody (H3K27ac, abcam, #ab177178, 1:200), anti-Histone H3 tri-methyl K27 (H3K27me3, CTS, #9733, 1:100), anti-Histone H3 tri-methyl K4 (H3K4me3, abcam, ab213224, 1:200), and goat anti-rabbit IgG secondary antibodies (abcam, #ab7085, 1:200). PCR cycle numbers were optimized for different factors (ATAC-seq, 13−15 cycles; histone modification CUT&Tag-seq: 15−18 cycles). The multiplexed libraries were sequenced using Novaseq 6000 (Illumina) for paired-end 150 cycles.

### Epigenetic sequencing data pre-processing

Raw paired-end reads were first assessed with FastQC (v0.12.1) and then adapter-trimmed and quality-filtered with fastp (v0.24.0), with automatic paired-end adapter detection enabled. Filtered reads were mapped to the mouse mm10 primary genome assembly with Bowtie2 (v2.5.3) (‘--very-sensitive -X 2000 --no-mixed --no-discordant’ for ATAC-seq, ‘--local --very-sensitive --no-mixed --no-discordant --phred33 -I 10 -X 700’ for CUT&Tag-seq).

Properly paired alignments with mapping quality ≥30 were retained with SAMtools (v1.9); mitochondrial alignments were discarded and duplicates removed with Picard MarkDuplicates (v2.20.4) (REMOVE_DUPLICATES=true). Tn5 insertion-site offsets were corrected with deepTools alignmentSieve (v3.5.5) (--ATACshift), and CPM-normalized bigWig tracks at 1-bp bins were generated with bamCoverage after excluding mouse ENCODE blacklist regions.

Peaks were called per sample from the shifted BAM files with MACS2 (v2.2.9.1) (‘-f BAMPE -g mm --min-length 100 --keep-dup all --nolambda --bdg -q 0.01’ for ATAC-seq, ‘-f BAMPE -g mm --keep-dup all’ for CUT&Tag-seq, H3K4me3 and H3K27ac peaks in narrow-peak mode with a q-value threshold of 0.01, and H3K27me3-enriched domains in broad-peak mode (‘--broad --broad-cutoff 0.1 –nolambda’)). Peaks overlapping any single blacklist interval by ≥25% of their length were removed with bedtools (v2.30.0). Consensus regions were assembled with GenomicRanges (v1.50.2) after excluding mitochondrial and blacklist-overlapping regions, retaining regions supported by peaks in at least two biological replicates within any experimental group. Paired-end reads were quantified over these regions with summarizeOverlaps (GenomicAlignments v1.34.1) in Union mode without strand specificity.

Differential accessibility was tested with DESeq2 (v1.38.3), using condition or genotype as the design factor, after excluding peaks with fewer than 10 total counts across the samples of each comparison. Peaks with adjusted *P* < 0.05 and |log_2_FC| > 0.5 were considered differentially accessible. Selected peak sets were annotated with ChIPseeker (v1.34.1) together with TxDb.Mmusculus.UCSC.mm10.knownGene (v3.10.0) and org.Mm.eg.db (v3.16.0), defining promoters as ±3 kb around transcription start sites. GO enrichment was performed with getEnrichedGO in ChIPpeakAnno (v3.32.0) (maxP = 0.01, minGOterm = 10).

### Motif enrichment and transcription-factor footprinting analysis

Motif enrichment within differentially accessible regions was assessed with HOMER findMotifsGenome.pl (v5.1) on the mm10 genome (-size 200, -mask, motif lengths of 4–14 bp), using the HOCOMOCO v14 CORE collection in HOMER format for known motifs.

For TOBIAS (v0.17.3), filtered, deduplicated BAM files were merged within each group; Tn5 sequence bias was corrected with ATACorrect, footprint scores were computed with ScoreBigwig, and differential binding was inferred with BINDetect over common consensus regions using the JASPAR 2026 CORE vertebrate non-redundant motif collection in MEME format.

As a complementary approach, RGT-HINT (v1.0.2) was run on group-merged BAM files and group-specific merged peaks: footprints were detected with --atac-seq --paired-end --organism=mm10 and motifs matched against the configured RGT motif database, and differential transcription-factor activity and cleavage profiles were evaluated with rgt-hint differential including bias correction (--bc).

### Single-cell TCR analysis of mouse LvMet

The Cell Ranger (v4.0.0) vdj pipeline was used to assign TCR clonotype with GRCm38 (mm10) as the reference. The process involved calculating a TCR diversity metric that included clonotype frequency and barcode information. Quality control, dimensionality reduction and clustering were performed using Seurat. Cells were filtered out based on having UMI counts in the top 2% or total UMI counts less than 1000. Additionally, cells with gene count below 500 or in the top 2% gene count, as well as cells containing over 10% mitochondrial content, were excluded from downstream analysis.

### scRNA-seq pre-processing of mouse LvMet and HCC

Quality control, dimensionality reduction, and clustering were carried out separately for the LvMet and HCC datasets in Seurat (v4.3.1) under R (v4.2.2). Cells were removed when the number of detected genes (nFeature_RNA) fell below the 2.5th or exceeded the 97.5th percentile of the corresponding distribution, or when the mitochondrial transcript percentage (percent.mt) exceeded 10%. These filters remove low-quality cells and likely multiplets.

Filtered data were log-normalized (NormalizeData), and the 2,000 most variable genes were selected (FindVariableFeatures). S- and G2/M-phase scores were computed with CellCycleScoring using mouse-compatible cell-cycle gene sets and regressed out during centering and scaling (ScaleData) to control for cell-cycle-associated transcriptional variation.

PCA was run on the scaled matrix of variable genes, and the number of principal components (PCs) for downstream analysis was chosen from the elbow plot and cumulative variance explained, retaining enough PCs to account for >90% of the variance.

A shared nearest-neighbor graph (FindNeighbors) was used for Louvain clustering (FindClusters; algorithm = 1, resolution = 1.0), and clusters were visualized by t-SNE or UMAP. Clusters and cells showing incompatible lineage-marker co-expression (e.g., epithelial plus immune markers) were manually reviewed as putative doublets or contaminants and removed where appropriate. Markers enriched in each cluster were identified with FindAllMarkers (Wilcoxon rank-sum test, Bonferroni correction) to support cell-type annotation.

ILTCs from the LvMet and HCC datasets were pooled for joint analysis. After re-normalization, 2,000 features shared across the input objects were selected with SelectIntegrationFeatures, and S- and G2/M-phase scores were again regressed out during centering and scaling. PCA on these features was followed by retention of the first 40 PCs, which were used for batch correction with Harmony (v1.2.0) (RunHarmony; grouping variable “sample”), shared nearest-neighbor graph construction, Louvain clustering at resolutions of 0.5 to 1.5, and t-SNE and UMAP visualization.

### Single-cell differentiation potential and trajectory analysis

Relative differentiation states of ILTC subpopulations were inferred with CytoTRACE (v0.3.3), run with default parameters on the raw gene-count matrix extracted from the Seurat object: higher scores denote greater predicted differentiation potential (a less differentiated state). Scores were overlaid on the precomputed UMAP embedding for visualization (**Fig. 2D**, top).

Pseudotime was inferred with Monocle3 (v1.0.0). A cell_data_set object was built from the raw counts, cell metadata, and gene annotations and preprocessed with preprocess_cds using 20 principal components. The Seurat-derived UMAP embedding was imported into the Monocle3 object, and cells were clustered (cluster_cells) and ordered along a principal graph learned in this imported UMAP space (learn_graph). Guided by the CytoTRACE results, the naiveNKT population was set as the trajectory root (order_cells), and the trajectory and pseudotime distributions were rendered with plot_cells (**Fig. 2D**, bottom).

### Innate lymphoid progenitor-associated gene signature identification

To characterize the transcriptional features associated with innate lymphoid cell differentiation, the publicly available GSE163452 dataset was obtained and processed using the same quality-control, normalization, dimensionality-reduction, and clustering procedures described above. ILC1 and NK cell populations were distinguished based on the expression of lineage-associated marker genes. Specifically, *ITGA1*, *CXCR6*, and *CD200R1* were used as ILC1-associated markers, whereas *ITGA2* was used as an NK cell-associated marker. ILC1 cells were subsequently extracted for pseudotime analysis using Monocle (v2.26.0). To identify genes associated with the inferred ILC1 differentiation trajectory, highly variable genes identified within the ILC1 population were combined with the genes used for pseudotime trajectory construction. Gene expression values were normalized using cell-specific size factors estimated by Monocle, followed by Ln transformation. For each selected gene, Spearman’s rank correlation analysis was performed to evaluate the association between normalized gene expression and pseudotime across ILC1 cells. The resulting *P* values were adjusted for multiple testing using the Benjamini-Hochberg method. Genes with an adjusted *P* value < 0.05 were considered significantly associated with pseudotime and retained as candidate genes defining the ILC1 progenitor-associated gene signature. The Spearman correlations and corresponding adjusted *P* values were listed in **Supplementary Table 1**.

### Reanalysis of a human colorectal cancer LvMet scRNA-seq dataset

To examine ILTC characteristics in human colorectal cancer LvMet, gene-expression count matrices and accompanying metadata for GSE164522 were downloaded from the Gene Expression Omnibus ^25^. A unified expression matrix and Seurat object were constructed from the genes detected across all samples, and patient identifiers (P08–P17) and tissue-source annotations were harmonized between samples. The integrated dataset comprised primary colorectal tumors, adjacent normal colon, liver metastases, adjacent normal liver, peripheral blood mononuclear cells, and lymph nodes. Tissue-associated comparisons were subsequently limited to liver metastases and adjacent normal liver.

Reanalysis was restricted to cells that had passed quality control in the original study. After normalization, the 2,000 most variable genes were selected with FindVariableFeatures (variance-stabilizing transformation, vst), and centered, scaled expression values were subjected to principal component analysis (PCA). Patient identity (metadata field ‘ID’) served as the batch variable for batch correction with Harmony (v1.2.0).

Cells were clustered without supervision on the first 20 Harmony-corrected dimensions using the Louvain algorithm across resolutions of 0.4-1.6. Cluster-enriched markers were detected with FindAllMarkers, and cell identities were assigned from these markers together with canonical lineage markers: T cells (*CD3D*, *CD3E*, *CD3G*), NK cells (*NCR1*, *KLRF1*), B cells (*CD79A*, *MS4A1*), plasma cells (*JCHAIN*, *MZB1*), myeloid cells (*LYZ*, *FCN1*, *C1QC*), and mast cells (*TPSAB1*). ILC annotation relied on combined expression of *KIT*, *XCL1*, and *IL4I1*, the absence of a canonical T-cell transcriptional program, and comparison with NK- and mast-cell markers. Non-immune populations were identified by lineage markers such as *EPCAM*, *KRT8*, and *CLDN3* for epithelial cells. Putative doublets and contaminating populations, flagged by incompatible lineage-marker co-expression or non-immune expression profiles, were excluded where appropriate. The workflow was then repeated on the retained immune cells, followed by UMAP visualization and final cell-type annotation.

iNKT and MAIT cells were identified from paired single-cell TCR-sequencing data, carrying forward only cells with matched TCR α- and β-chain rearrangements. iNKT cells were defined by the characteristic TRAV10–TRAJ18 α-chain rearrangement, and MAIT cells by TRAV1-2 α chains paired with TRAJ33, TRAJ20, or TRAJ12. Among the remaining TCR-positive CD8⁺ T cells, those meeting neither definition were classified as conventional CD8⁺ T cells (convCD8T); MAIT and iNKT cells were collectively termed αβ ILTCs.

The three TCR-defined subsets were extracted and merged into a dedicated Seurat object, after which the 2,000 most variable genes were reselected, and the data were scaled and subjected to PCA. The first 35 principal components were used for batch correction with Harmony (v1.2.0) (‘ID’ as batch variable), for Louvain clustering at resolutions of 0.5–1.5, and for t-SNE and UMAP visualization.

Markers distinguishing MAIT, iNKT, and convCD8T cells were detected with FindAllMarkers. For visualization, expression values were centered and scaled on the RNA assay with ScaleData; selected markers were displayed as a DoHeatmap grouped by subset, and representative genes were shown as FeaturePlots. Violin plots were used to compare the expression distributions of *TIGIT*, *CTLA4*, *PDCD1*, *TOX*, and *LAG3* between liver metastases and adjacent normal liver within the αβILTC and convCD8T populations (**Fig. 3C**).

Tissue-associated transcriptional differences were tested separately within each population (ILTC and convCD8T) using limma (v3.46.0), comparing liver metastases with adjacent normal liver. Genes with adjusted *P* < 0.05 and |log_2_FC| > 0.25 were considered differentially expressed.

Gene Ontology (GO) biological process enrichment was run separately on genes upregulated in metastases and in adjacent normal liver using enrichGO (clusterProfiler v4.6.2; org.Hs.eg.db v3.16.0). For each tissue-associated gene set, the five most significant terms by q value were plotted as horizontal bars grouped by tissue compartment, with bar length encoding −Log_10_(*q* value).

### T-cell state scoring

Naïve, effector, and exhaustion gene sets previously reported ^49^ were used to profile the states of MAIT, iNKT, and convCD8T cells across tissue compartments. Per-cell module scores were computed with Seurat’s ‘AddModuleScore’ module. The same procedure was applied to mouse ILTCs using mouse orthologs of the signature genes.

For the human dataset, scoring was restricted to cells from liver metastases and adjacent normal liver. Score distributions were plotted as density curves and box plots, and tissue-group differences were tested with the Wilcoxon rank-sum test within each T-cell subset.

For gene-set-associated chromatin signal from ATAC-seq and CUT&Tag-seq, human T-cell state gene sets (naïve, effector function, exhaustion) were converted to mouse orthologs, and genomic coordinates were assigned with TxDb.Mmusculus.UCSC.mm10.knownGene and gene identifiers mapped with org.Mm.eg.db.

Normalized ATAC-seq and H3K27ac signals were quantified within ±3 kb of transcription start sites using deepTools ‘computeMatrix’ in reference-point mode with 50-bp bins, whereas H3K27me3 signals were summarized in scale-regions mode with gene bodies scaled to 10 kb and flanked by 3-kb upstream and downstream regions. Regions were oriented according to gene strand; missing values were set to zero, and regions with exclusively zero signal were excluded. Heatmaps and mean signal profiles were drawn with plotHeatmap and plotProfile, respectively.

## Data availability

Raw sequencing reads have been deposited at the China National Center for Bioinformation (CNCB) under accession number PRJCA080159. The processed Seurat objects of scRNA-seq and scTCR-seq assays are available at Zenodo accession number 19066252 (10.5281/zenodo.19066252). All data are included in the Supplementary Information or available from the authors, as are unique reagents used in this study.

## Code availability

Custom codes used in this study have been deposited at GitHub and are available at https://github.com/chuangzhao0601/ILTC-Inhibits-Liver-Metastasis-via-Znf683.git.

## Acknowledgement

L.T. is supported by the General Program of the National Natural Science Foundation of China (NSFC) (Grant No. 82573221), the Foundation for Innovative Research Groups of the NSFC (Grant No. 82521103), and the Young Talents Program of SYSUCC (Grant No. YTP-SYSUCC-0045).

## Contributions

C.Z., H-Y.H. and L.T. conceived the idea and performed most of the experiments. C.Z. and L.T. performed bioinformatic analyses. X-N.Z. assisted library preparation for epigenetic profiling. J-M.Z. assisted with mouse genotyping. Y-T.L., S-S.M., L.F. provided reagents and expertise and participated in data analysis. L.T. wrote the manuscript. All co-authors have read and approved the manuscript.

## Competing Interests

The authors disclose no potential conflicts of interest.

## Notes

### Competing Interest Statement

The authors have declared no competing interest.

## References

1. Ruf, B., Greten, T.F. & Korangy, F. Innate lymphoid cells and innate-like T cells in cancer - at the crossroads of innate and adaptive immunity. Nat Rev Cancer 23, 351–371 (2023).

2. Oliveira, G. & Wu, C.J. Dynamics and specificities of T cells in cancer immunotherapy. Nat Rev Cancer 23, 295–316 (2023).

3. Hackstein, C.P. & Klenerman, P. MAITs and their mates: “Innate-like” behaviors in conventional and unconventional T cells. Clin Exp Immunol 213, 1–9 (2023).

4. Darrigues, J., Almeida, V., Conti, E. & Ribot, J.C. The multisensory regulation of unconventional T cell homeostasis. Semin Immunol 61-64, 101657 (2022).

5. Dadi, S. et al. Cancer Immunosurveillance by Tissue-Resident Innate Lymphoid Cells and Innate-like T Cells. Cell 164, 365–377 (2016).

6. Zheng, C. et al. Landscape of Infiltrating T Cells in Liver Cancer Revealed by Single-Cell Sequencing. Cell 169, 1342–1356.e1316 (2017).

7. Li, Y.R., Zhou, K., Zhu, Y., Halladay, T. & Yang, L. Breaking the mold: Unconventional T cells in cancer therapy. Cancer Cell 43, 317–322 (2025).

8. Morgan, R.C. & Kee, B.L. Genomic and Transcriptional Mechanisms Governing Innate-like T Lymphocyte Development. J Immunol 209, 208–216 (2022).

9. Pellicci, D.G., Koay, H.F. & Berzins, S.P. Thymic development of unconventional T cells: how NKT cells, MAIT cells and γδ T cells emerge. Nat Rev Immunol 20, 756–770 (2020).

10. Mackay, L.K. et al. Hobit and Blimp1 instruct a universal transcriptional program of tissue residency in lymphocytes. Science 352, 459–463 (2016).

11. Yomogida, K. et al. Hobit confers tissue-dependent programs to type 1 innate lymphoid cells. Proc Natl Acad Sci U S A 118 (2021).

12. Yu, J. et al. Liver metastasis restrains immunotherapy efficacy via macrophage-mediated T cell elimination. Nat Med 27, 152–164 (2021).

13. Narni-Mancinelli, E. et al. Fate mapping analysis of lymphoid cells expressing the NKp46 cell surface receptor. Proc Natl Acad Sci U S A 108, 18324–18329 (2011).

14. Hammond, K.J. et al. CD1d-restricted NKT cells: an interstrain comparison. J Immunol 167, 1164–1173 (2001).

15. Huang, H.Y. et al. Alternations in inflammatory macrophage niche drive phenotypic and functional plasticity of Kupffer cells. Nat Commun 15, 9337 (2024).

16. Morvan, M.G. & Lanier, L.L. NK cells and cancer: you can teach innate cells new tricks. Nat Rev Cancer 16, 7–19 (2016).

17. Silver, J.S. & Humbles, A.A. NK cells join the plasticity party. Nat Immunol 18, 959–960 (2017).

18. Reiley, W.W. et al. Regulation of T cell development by the deubiquitinating enzyme CYLD. Nat Immunol 7, 411–417 (2006).

19. Liang, J. et al. Tespa1 regulates T cell receptor-induced calcium signals by recruiting inositol 1,4,5-trisphosphate receptors. Nat Commun 8, 15732 (2017).

20. van Gisbergen, K.P. et al. Mouse Hobit is a homolog of the transcriptional repressor Blimp-1 that regulates NKT cell effector differentiation. Nat Immunol 13, 864–871 (2012).

21. Parga-Vidal, L., et al. Hobit identifies tissue-resident memory T cell precursors that are regulated by Eomes. Sci Immunol 6 (2021).

22. Friedrich, C. et al. Effector differentiation downstream of lineage commitment in ILC1s is driven by Hobit across tissues. Nat Immunol 22, 1256–1267 (2021).

23. Di Pilato, M. et al. CXCR6 positions cytotoxic T cells to receive critical survival signals in the tumor microenvironment. Cell 184, 4512–4530.e4522 (2021).

24. Coulibaly, A.S.K. et al. Id2 levels determine the development of effector vs. exhausted tissue-resident memory CD8(+) T cells during CNS chronic infection. Cell Rep 44, 115861 (2025).

25. Liu, Y. et al. Immune phenotypic linkage between colorectal cancer and liver metastasis. Cancer Cell 40, 424–437.e425 (2022).

26. Jayasinghe, R.G. et al. Single-cell transcriptomic profiling reveals diversity in human iNKT cells across hematologic tissues. Cell Rep 44, 115587 (2025).

27. Bugaut, H. et al. A conserved transcriptional program for MAIT cells across mammalian evolution. J Exp Med 221 (2024).

28. Vieira Braga, F.A., et al. Blimp-1 homolog Hobit identifies effector-type lymphocytes in humans. Eur J Immunol 45, 2945–2958 (2015).

29. Ducimetière, L. et al. Conventional NK cells and tissue-resident ILC1s join forces to control liver metastasis. Proc Natl Acad Sci U S A 118 (2021).

30. Buechel, H.M., Stradner, M.H. & D’Cruz, L.M. Stages versus subsets: Invariant Natural Killer T cell lineage differentiation. Cytokine 72, 204–209 (2015).

31. Zhou, C., Dong, C., Zhao, W. & Liang, F.S. Hierarchical interplay between H3K27ac and H3K4me3 in transcriptional regulation. Nat Commun 17 (2026).

32. Smith, N.P., et al. Resident memory T cell development is gradual and shows AP-1 gene expression in mature cells. JCI Insight 10 (2025).

33. Chandler, J. et al. Tissue-resident memory CD4(+) T cells are sustained by site-specific levels of self-renewal and continuous replacement. Elife 14 (2025).

34. Correia, A.L. et al. Hepatic stellate cells suppress NK cell-sustained breast cancer dormancy. Nature 594, 566–571 (2021).

35. Chou, C. et al. Programme of self-reactive innate-like T cell-mediated cancer immunity. Nature 605, 139–145 (2022).

36. Kaech, S.M. & Cui, W. Transcriptional control of effector and memory CD8+ T cell differentiation. Nat Rev Immunol 12, 749–761 (2012).

37. De Obaldia, M.E. et al. T cell development requires constraint of the myeloid regulator C/EBP-α by the Notch target and transcriptional repressor Hes1. Nat Immunol 14, 1277–1284 (2013).

38. Lee, C.H. et al. C/EBPδ drives interactions between human MAIT cells and endothelial cells that are important for extravasation. Elife 7 (2018).

39. Shen, J. et al. Krüppel-like factors 2 and 3 regulate T cell exhaustion by directing T cell residency and migration. Immunity 59, 1287–1305.e1287 (2026).

40. Chow, A., Perica, K., Klebanoff, C.A. & Wolchok, J.D. Clinical implications of T cell exhaustion for cancer immunotherapy. Nat Rev Clin Oncol 19, 775–790 (2022).

41. Alli, R. & Youngblood, B. BACH2 the future. Nat Immunol 27, 388–389 (2026).

42. Chan, J.D. et al. FOXO1 enhances CAR T cell stemness, metabolic fitness and efficacy. Nature 629, 201–210 (2024).

43. Meyran, D. et al. T(STEM)-like CAR-T cells exhibit improved persistence and tumor control compared with conventional CAR-T cells in preclinical models. Sci Transl Med 15, eabk1900 (2023).

44. Conlon, K.C. et al. Redistribution, hyperproliferation, activation of natural killer cells and CD8 T cells, and cytokine production during first-in-human clinical trial of recombinant human interleukin-15 in patients with cancer. J Clin Oncol 33, 74–82 (2015).

45. Beltra, J.C. et al. IL2Rβ-dependent signals drive terminal exhaustion and suppress memory development during chronic viral infection. Proc Natl Acad Sci U S A 113, E5444–5453 (2016).

46. Naing, A. et al. Initial safety and efficacy results from a first-in-human, phase 1/2 study of SAR445877, an anti-PD-1/IL-15 fusion protein, for patients with advanced solid tumors. Journal of Clinical Oncology 43, 2572–2572 (2025).

47. Amsen, D., van Gisbergen, K., Hombrink, P. & van Lier, R.A.W. Tissue-resident memory T cells at the center of immunity to solid tumors. Nat Immunol 19, 538–546 (2018).

48. Chen, B. et al. In vivo-compatible spatial multi-omics via hydrogen peroxide-independent APEX2 labeling. Nat Chem Biol (2026).

49. Chu, Y. et al. Pan-cancer T cell atlas links a cellular stress response state to immunotherapy resistance. Nat Med 29, 1550–1562 (2023).

