## SupplementaryFigures for "Znf683 links innate-like T cell differentiation to immune surveillance against liver metastasis"

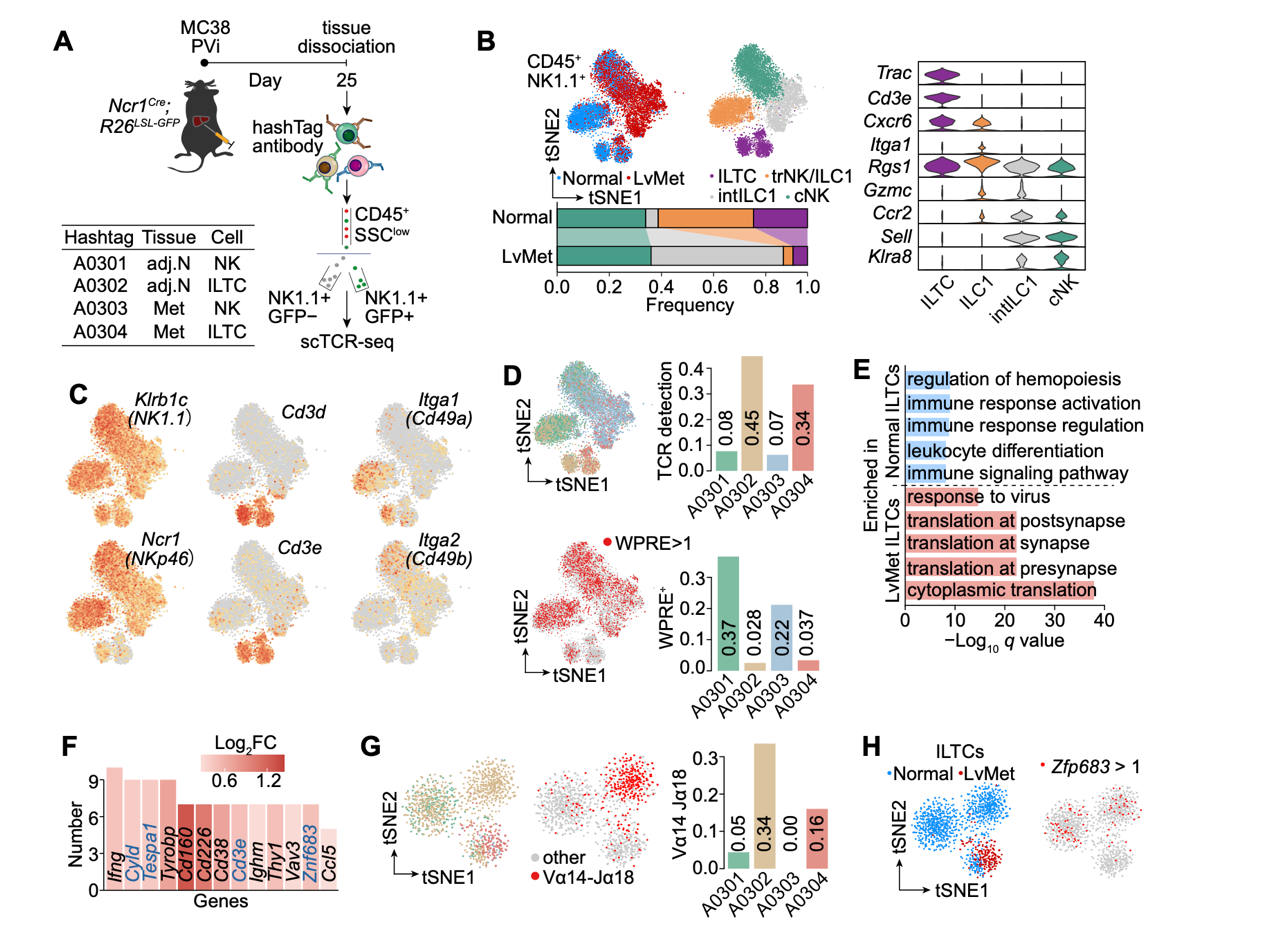

**Supplementary Figure 1. scRNA-seq and scTCR-seq analysis of NK1.1^+^ innate lymphoid cells isolated from MC38 liver metastasis (LvMet) and adjacent normal liver**

**A.** Schematic of the experimental design. Prior to fluorescence-activated cell sorting to purify DAPI^−^ CD45^+^ SSC^low^ lymphoid cells, the single-cell suspension was labeled with antibodies conjugated to distinct hashtags. Hashtag-labeled NK1.1^+^ cells from LvMet and adjacent normal liver (adj.N), comprising the GFP^+^ and GFP^−^ fractions, were pooled for scRNA-seq integrated with scTCR-seq.

**B.** UMAP embedding annotating the clusters of distinct NK1.1+ populations (left), including innate-like T cells (ILTCs), tissue-resident NK cells/type 1 innate lymphoid cells (trNK/ILC1), intermediate type 1 innate lymphoid cells (intILC1), and conventional NK cells (cNK). Expression of marker genes for each population is shown in the stacked violin plots.

**C.** Feature plots showing the expression of NK1.1 (encoded by *Klrb1c*), the NK cell marker NKp46 (encoded by *Ncr1*), the T cell markers CD3δ and CD3ε (encoded by *Cd3d* and *Cd3e*), and the integrin subunits specific for trNK/ILC1 (CD49a) and cNK (CD49b).

**D.** UMAP plots showing the hashtag distribution (top left) and WPRE expression (bottom left). TCRs were detected mainly in the NK1.1^+^ GFP^−^ ILTC populations (A0302 and A0304), whereas the NK1.1^+^ GFP^+^ NK populations (A0301 and A0303) showed higher WPRE expression. The woodchuck hepatitis virus posttranscriptional regulatory element (WPRE), located downstream of the GFP coding cassette, was captured as a transcript tag marking Cre-mediated recombination.

**E.** Gene ontology analysis showing the pathways differentially enriched in ILTCs isolated from LvMet and adjacent normal liver.

**F.** Top 10 Gene Ontology pathways enriched in ILTCs from adjacent normal liver (from the analysis in **E**). For each pathway, the bars show the number of enriched genes, colored by the fold change of the associated genes in normal liver ILTCs versus LvMet ILTCs. Genes shared between the MC38 LvMet model and the hepatocellular carcinoma (HCC) model (HCC, **Fig. S2**) are labeled in blue.

**G.** UMAP showing the re-clustering of TCR+ cells (left). Cells carrying the iNKT-specific TCR recombination (Vα14-Jα18) are highlighted (middle). Bar plot showing the iNKT fraction in each population (right).

**H.** UMAP showing the source of the ILTCs (left) and a feature plot showing Znf683 expression (right).

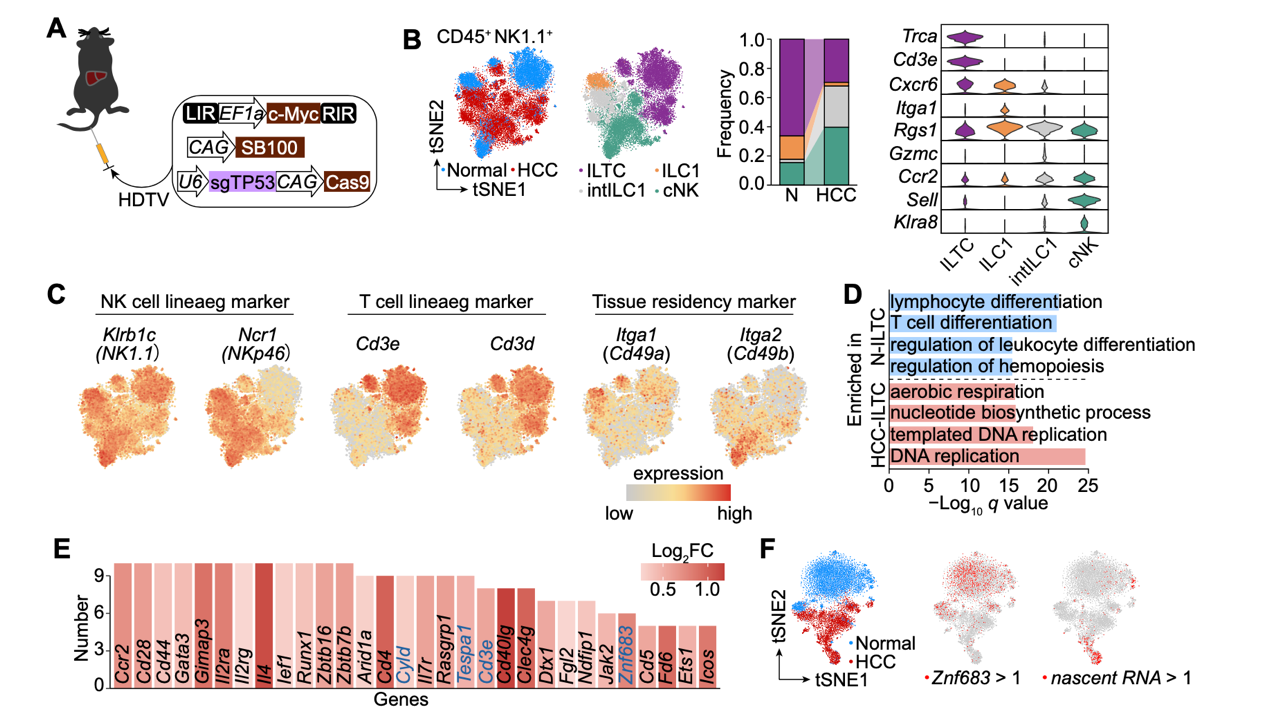

**Supplementary Figure 2. scRNA-seq analysis of NK1.1^+^ innate lymphoid cells isolated from an autochthonous hepatocellular carcinoma (HCC) model**

**A.** Schematic showing the generation of the HCC model by hydrodynamic tail vein co-injection of three plasmids. The Sleeping Beauty transposase (SB100) mediates stable integration of the c-Myc oncogene into the mouse genome, resulting in Myc overexpression. The U6-sgTP53-CAG-Cas9 plasmid transiently expresses Cas9 and a single guide RNA targeting TP53, resulting in knockout of the tumor suppressor gene TP53.

**B.** UMAP embedding annotating the clusters of distinct NK1.1+ populations (left), including ILTCs, trNK/ILC1, intILC1, and cNK. Stacked bar plots showing the proportions of each population in HCC and adjacent normal tissue (N) (middle). Expression of marker genes for each population is shown in the stacked violin plots (right).

**C.** Feature plots showing the expression of the NK cell lineage markers (Klrb1c and Ncr1), the T cell markers (Cd3d and Cd3e), and the tissue-residency markers (CD49a and CD49b).

**D.** Gene ontology analysis showing the pathways differentially enriched in ILTCs isolated from HCC and adjacent normal liver.

**E.** Top 10 gene ontology pathways enriched in ILTCs from adjacent normal liver (from the analysis in **D**). For each pathway, the bars show the number of enriched genes, colored by the fold change of the associated genes in normal-liver ILTCs versus HCC ILTCs. Genes shared between the MC38 LvMet model (**Fig. S1**) and HCC are labeled in blue.

**F.** UMAP showing the tissue source of the ILTCs (left) and a feature plot showing Znf683 expression (right).

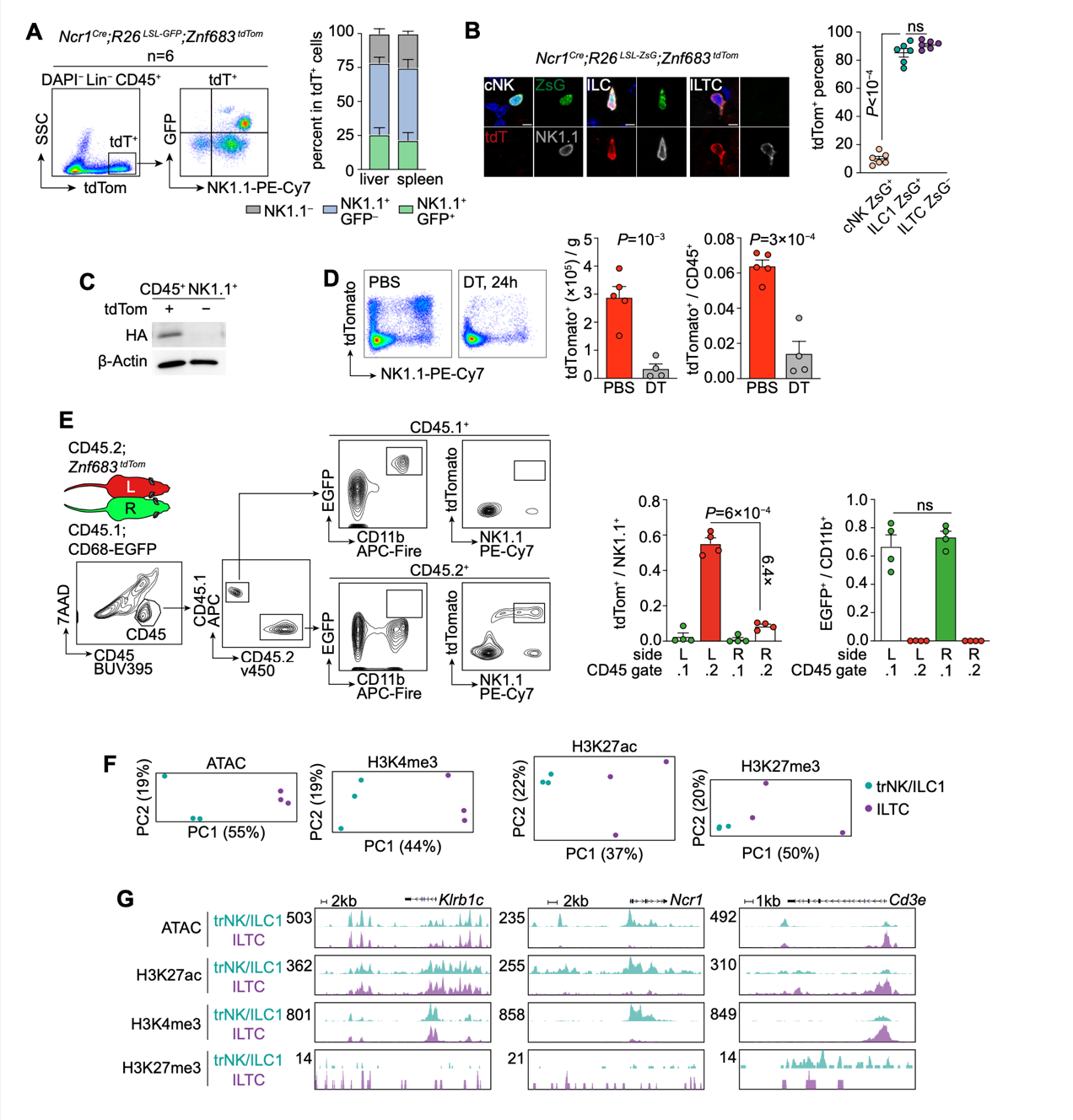

**Supplementary Figure 3. *Znf683^tdTom^* reporter mice for fluorescent tracing and genetic ablation of tissue-resident innate lymphoid cells**

**A.** Flow cytometry gating of tdTom^+^ cells in DAPI^−^ lineage^−^ CD45^+^ SSC^low^ cells (left). The percentages of the different tdTom^+^ populations in the liver and spleen, including NK1.1^−^ cells (e.g., tissue-resident memory T cells), ILTCs (NK1.1^+^ GFP^−^), and NK cells (NK1.1^+^ GFP^+^), are shown in the stacked bar plot (right).

**B.** Fluorescence imaging of liver frozen sections identifying cNKs (ZsG^+^ tdTom^−^), trNK/ILC1s (ZsG^+^ tdTom^+^), and ILTCs (ZsG^−^ tdTom^+^) (left). Flow cytometry quantification of tdTom expression in each population is shown in the dot plot (right).

**C.** HA-tag western blotting of 1×10^7^ FACS-purified splenic NK1.1^+^ cells isolated from *Znf683^tdTom^* mice and wild-type controls.

**D.** Flow cytometry quantification showing the profound reduction of tdTom^+^ cells 24 hours after intraperitoneal injection of 200 ng diphtheria toxin (DT). The absolute number of tdTom^+^ cells in the liver and their percentage among CD45^+^ cells are shown in the bar plots.

**E.** Schematic of the parabiosis experiment and flow cytometry gating of EGFP^+^ circulating myeloid cells (upper left) and tdTom^+^ resident lymphoid cells (lower left). The percentages of tdTom^+^ cells among NK1.1^+^ cells and of EGFP^+^ cells among CD11b^+^ cells in the CD45.1 (R, right side) and CD45.2 (L, left side) parabionts are shown in the bar plots.

**F.** PCA plots showing chromatin accessibility (ATAC-seq) and histone modifications (H3K4me3, H3K27ac, H3K27me3; CUT&Tag) in GFP^+^ trNK/ILC1 and GFP^−^ ILTC populations.

**G.** Genome browser tracks showing chromatin accessibility at lineage marker loci, including *Klrb1c* (NK1.1), *Ncr1*, and *Cd3e*. *Klrb1c* is accessible in both trNK/ILC1 and ILTC, whereas the NK marker *Ncr1* and the T cell marker *Cd3e* are accessible in trNK/ILC1 and ILTC, respectively.

Numbers of animals used in each group are either indicated in the plot (**A**) or shown as individual points in the plots (**B,D,E**). *P* values were calculated using two-tailed paired (**B,E**) or unpaired (**D**) Student’s *t*-test (ns, not significant).

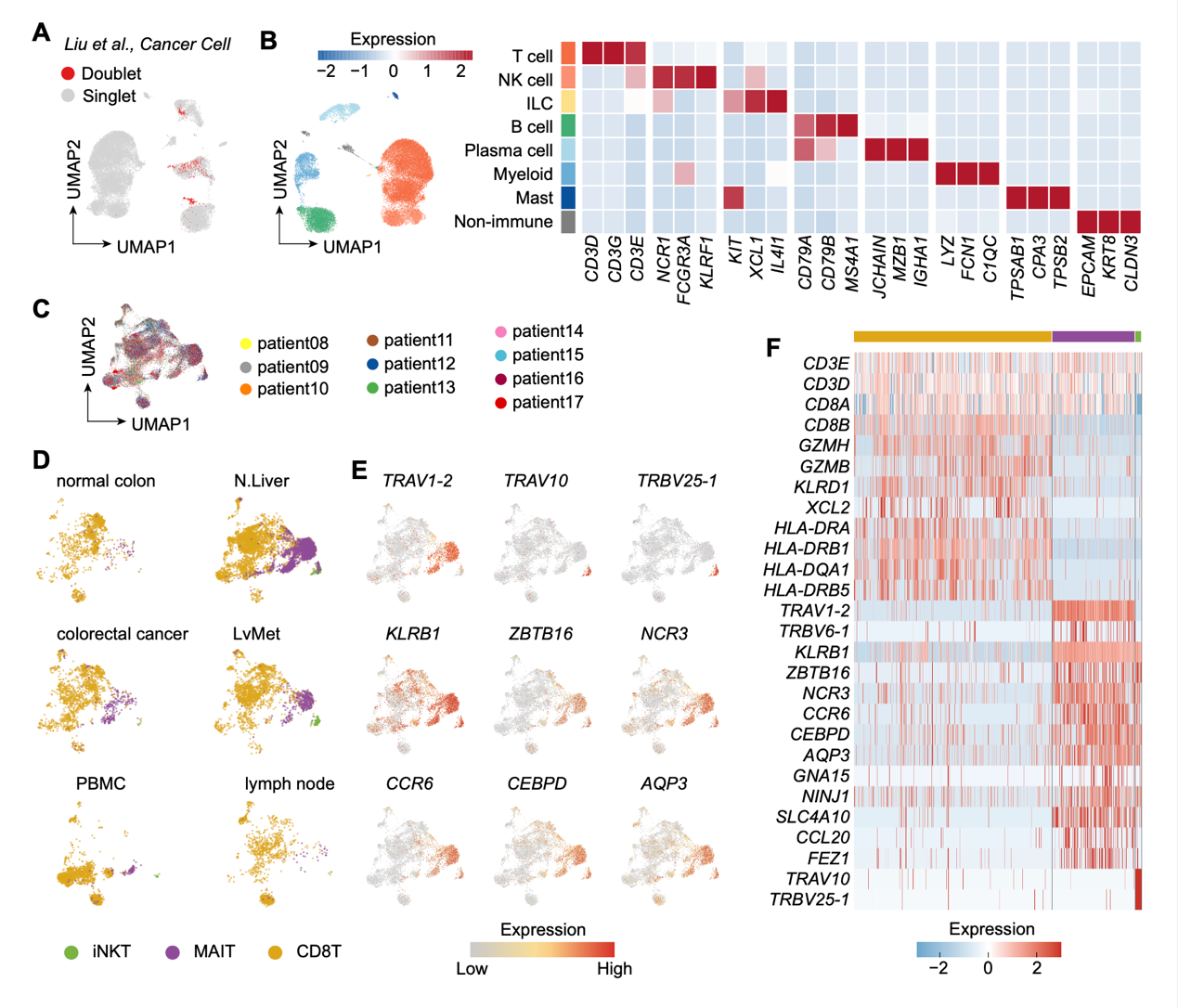

**Supplementary Figure 4. Re-analysis of the scRNA-seq and scTCR-seq dataset from human colorectal cancer LvMet**

**A,B.** UMAP visualization of the scRNA-seq data from the original study (Liu et al., Cancer Cell). Doublets, identified by co-expression of two different lineage marker genes, are labeled (**A**). Distinct immune cell types and other stromal cells are annotated using the cell type-specific marker genes shown in the heatmap (three marker genes selected for each cell type) (**B**).

**C.** Re-clustering of ILTCs, annotated by patient source.

**D.** UMAP of ILTCs showing the tissue type of origin.

**E,F.** Feature plots (**E**) and heatmap (**F**) showing the expression of MAIT-specific and iNKT-specific genes.

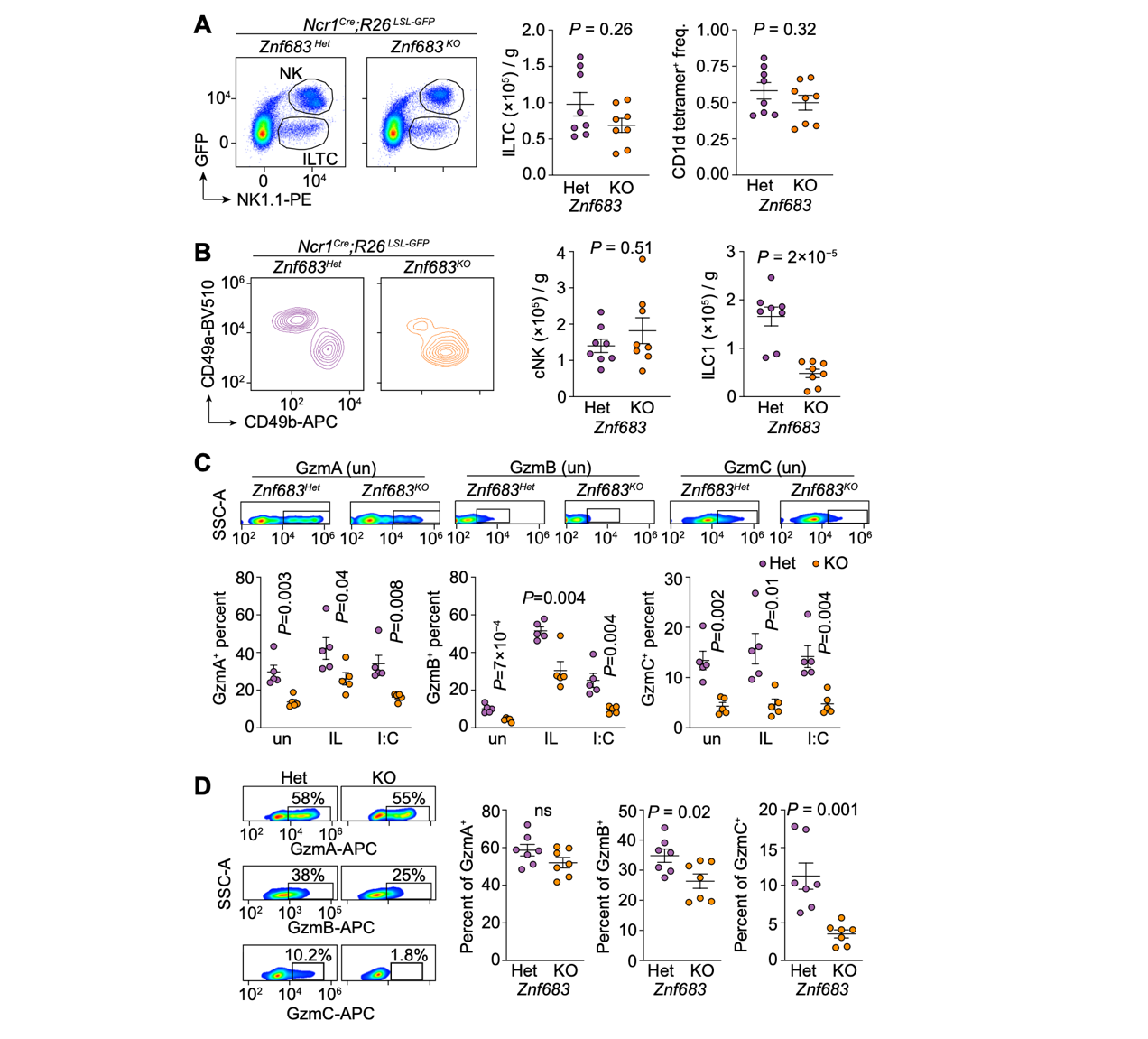

**Supplementary Figure 5. Znf683 is essential for the survival of liver trNK/ILC1 cells and granzyme expression in ILTCs**

**A.** Flow cytometry gating of NK1.1^+^ GFP^−^ ILTCs and NK1.1^+^ GFP^+^ NK cells in *Ncr1^Cre^; R26^LSL-GFP^* mice. Compared with Znf683 heterozygous (Het) littermate controls, Znf683 knockout (KO) did not significantly decrease ILTC numbers nor affect ILTC binding to α-GalCer-loaded CD1d tetramers.

**B.** Among GFP^+^ NK cells, the number of CD49b^+^ conventional NK (cNK) cells remained unchanged in the liver of Znf683^KO^ mice, whereas the number of CD49a^+^ trNK/ILC1 cells was markedly reduced.

**C.** Intracellular granzyme staining by flow cytometry showing that Znf683 is required for efficient degranulation of granzyme A (GzmA), granzyme B (GzmB), and granzyme C (GzmC) in *in vitro*-cultured ILTCs under unstimulated (Un), IL-2/IL-15-stimulated (IL), and poly(I:C)-stimulated conditions.

**D.** Comparison of GzmA, GzmB, and GzmC production in liver ILTCs from *Znf683^Het^* and *Znf683^KO^* mice 24 hours after intraperitoneal injection of 200 μg poly(I:C) for in vivo stimulation.

Numbers of animals used in each group (**A,B,D**) or the number of independent experiments (**C**) are shown as individual points in the plots. *P* values were calculated using two-tailed unpaired Student’s *t*-test (**A,B,C,D**) (ns, not significant).

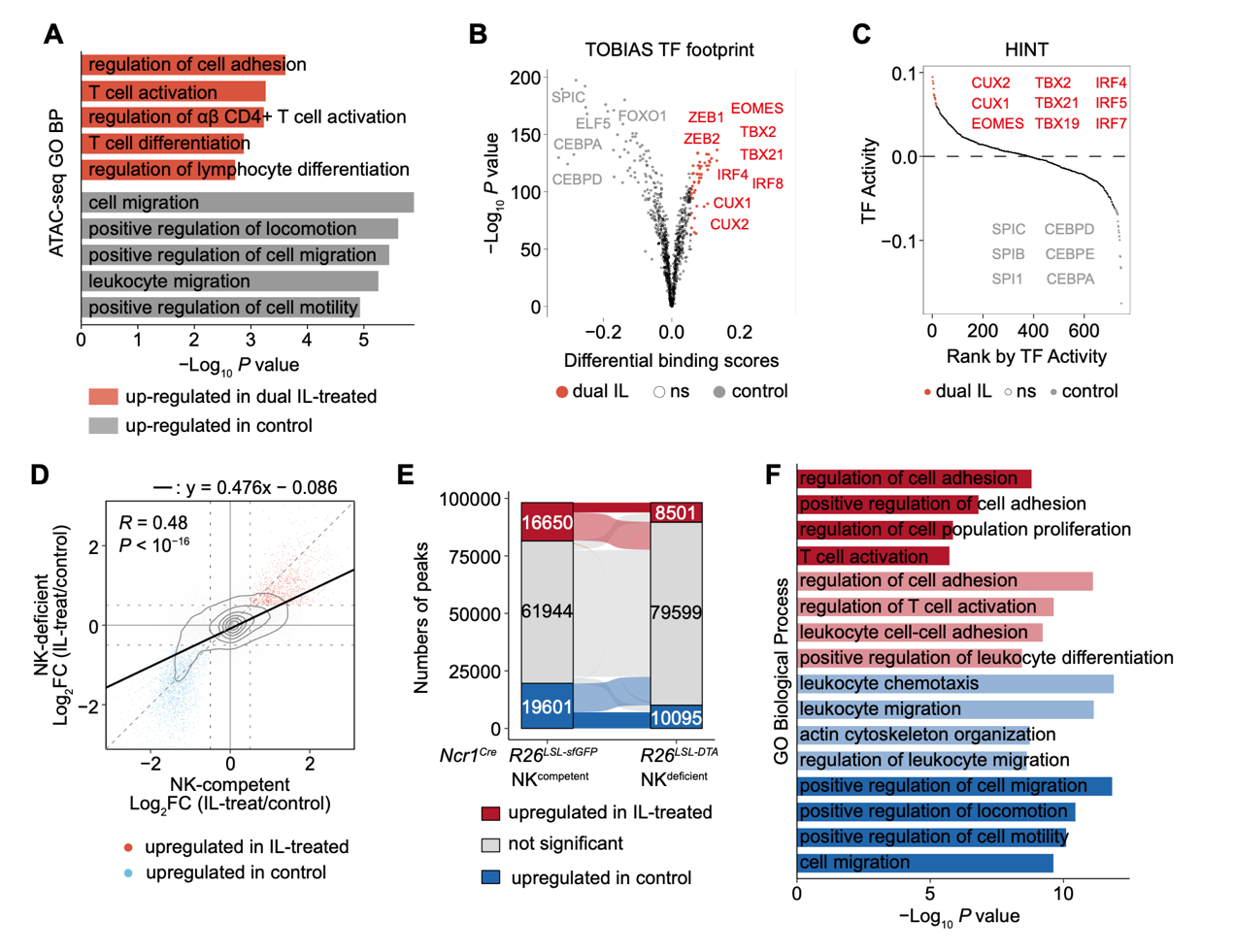

**Supplementary Figure 6. Effects of IL-7/IL-15 treatment and Znf683 on chromatin accessibility in ILTCs**

**A.** Gene Ontology (GO) Biological Process (BP) analysis of ATAC-seq from Znf683-competent ILTCs showing increased chromatin accessibility at genes related to T cell activation/differentiation and decreased accessibility at genes related to cell migration upon IL-7/IL-15 (dual IL) treatment.

**B,C,** Transcription factor footprint analyses using TOBIAS (Transcription factor Occupancy prediction By Investigation of ATAC-seq signal) (**B**) or HINT (HMM-based IdeNtification of Transcription factor footprints) (**C**). Both algorithms showed strong agreement, revealing a gain of T cell differentiation factors (T-bet/TBX21, EOMES) and a loss of naïve T cell factors (CEBPA, CEBPB) upon dual IL treatment.

**D.** Dot plot showing changes in chromatin accessibility upon dual IL treatment in the NK-competent (Ncr1^Cre^; R26^LSL-GFP^; x-axis) versus NK-deficient (Ncr1^Cre^; R26^LSL-DTA^; y-axis) background. Despite the high correlation, the slope is less than 1, indicating more substantial accessibility changes in the NK-competent background.

**E,F.** Sankey diagrams visualizing the partial disappearance of significant peak gains or losses in the NK-deficient background. Gene Ontology (GO) analysis of these disappearing peaks indicated that they are also related to enhanced T cell differentiation and decreased cell migration.
